# A Bromodomain and Extra-Terminal motif protein-dependent epigenetic–mitochondrial axis mediates cadmium cytotoxicity

**DOI:** 10.64898/2026.12.16.774550

**Authors:** Surinder Kumar, Angela H. Guo, Fardous El-Senduny, Durga Prasad Gannamedi, Mary E. Skinner, Guilherme M. Lavezzo, Felipe Beckedorff, Kiran Kurmi, Nupur K. Das, Yatrik Shah, Costas A. Lyssiotis, Evan A. Farkash, Yiqin Zuo, David B. Lombard

## Abstract

Cadmium (Cd) is a widespread pollutant that accumulates in the renal cortex and drives proximal tubular injury and chronic kidney disease, and lacks specific therapy. In a chemical screen for compounds conferring Cd resistance in proximal tubule cells, we identified bromodomain and extra-terminal (BET) protein inhibitors. Distinct BET inhibitors, including the clinical-stage agent mivebresib, and BRD4 knockdown all rescue Cd-induced death in mouse and human cells. Transcriptomic, metabolomic, and chromatin profiling reveal that Cd suppresses mitochondrial complex II (CII) subunit expression, impairs succinate dehydrogenase activity, inverts the succinate/fumarate ratio, and suppresses mitochondrial respiration. Mechanistically, Cd extensively remodels H3K27ac and BRD4 occupancy, whereas BET inhibition reverses most of these chromatin, transcriptional, and metabolite changes. In mice, Cd induces tubular injury, oxidative stress, and apoptosis, effects all attenuated by BET inhibitor co-administration. A common environmental toxicant thus impairs complex II through a BET-dependent mechanism that is pharmacologically reversible.

## Introduction

Cadmium (Cd) is a highly toxic heavy metal that represents a major occupational and environmental hazard, affecting millions of individuals worldwide^1, 2, 3, 4^. Exposure to Cd occurs primarily through ingestion of contaminated food or water, cigarette smoking, and industrial uses. Due to its efficient absorption, extremely long biological half-life (∼20-30 years in humans), and low rate of excretion, Cd accumulates in various tissues, adversely affecting organ function, particularly that of the kidney^5, 6, 7^. Cd damages renal proximal tubular epithelial cells (PTCs) by inducing the production of reactive oxygen species (ROS), leading to oxidative stress, inflammation, and apoptosis, ultimately impairing tubular reabsorption^8, 9^. Prolonged Cd exposure promotes renal fibrosis and structural damage to the renal cortex, driving chronic kidney disease (CKD) and kidney failure^8, 9, 10, 11^. Cd is carcinogenic, neurotoxic, and harmful to liver, bones, lungs, and reproductive health, with links to Alzheimer’s disease^12, 13^.

Cd is considered a contributor to chronic kidney disease of unknown etiology (CKDu), which occurs without common etiologies such as diabetes, hypertension, or known glomerular diseases^14, 15^. Significantly increased urinary Cd levels were observed in CKDu patients, at levels known to induce kidney damage^15^. Chelation therapies capable of removing Cd from the kidneys are currently lacking, leaving individuals exposed to Cd at continued risk of Cd-induced CKD and highlighting the need for therapeutic strategies that can prevent or mitigate Cd-induced kidney injury.

PTCs possess a high mitochondrial content to meet high energy demands required for nutrient reabsorption and transport^16^. Mitochondrial dysfunction plays critical roles in the pathogenesis of acute kidney injury (AKI) and CKD, underscoring the crucial importance of maintaining mitochondrial homeostasis for proper renal function^17^. Cd disrupts mitochondrial function by inhibiting the electron transport chain, impairing energy production, and weakening antioxidant defenses, leading to oxidative stress^18, 19, 20, 21, 22, 23^. Excessive ROS damages mitochondrial components and DNA, ultimately triggering apoptosis^24^.

The impact of mitochondrial metabolism on the epigenome has been well-documented^25, 26, 27^. Loss of mtDNA and associated metabolite changes, such as reduced acetyl-CoA levels, are linked to histone hypoacetylation and altered nuclear gene expression^26, 27^. Histone acetylation creates binding sites for “reader” proteins, including bromodomain and extra-terminal (BET) proteins. The BET family consists of four members: BRD2, BRD3, BRD4, and the testis-specific BRDT^28, 29^. The bromodomains of these proteins recognize acetylated lysines, while their extra-terminal (ET) domains recruit various complexes that modulate transcription^28, 29^. BRD4, the best-characterized member of the BET family, recruits the positive elongation factor b (P-TEFb) complex to chromatin and promotes transcription elongation and gene expression^30, 31, 32^. BRD4 also interacts with several repressive complexes and functions as a transcriptional repressor^33, 34, 35^.

Here, we show that numerous chemically distinct BETi mitigate acute Cd toxicity in PTCs, an effect recapitulated by genetic depletion of BRD4. Mechanistic studies demonstrate that Cd treatment alters histone acetylation, leading to redistribution of BRD4, resulting in perturbed expression of genes involved in mitochondrial metabolism. Our results demonstrate the interplay between the epigenome and mitochondria as targets of Cd in the context of renal injury and identify potential strategies for therapeutic intervention in Cd poisoning, for which specific treatments are currently lacking.

## Results

### High-throughput screening identifies BET inhibitors as suppressors of cellular Cd toxicity

In a previous study^36^, we screened a collection of 6,351 compounds for their ability to rescue cytotoxicity in mouse dermal fibroblasts treated with cadmium (Cd), the oxidative stressor paraquat (PQ), or the DNA methylating agent methyl methanesulfonate (MMS). Among the top hits of compounds that induced Cd resistance were multiple HDAC inhibitors (HDACi) and a BETi (Fig. 1A). To extend these studies into a more physiologically relevant cell type, we screened an epigenetic-focused library of 932 compounds for their ability to rescue Cd cytotoxicity in the mouse renal PTC line, PTC22. Strikingly, numerous BETi were identified as hits (Fig. 1B). We did not identify any HDACi in this screen. Moreover, two structurally distinct HDACi, trichostatin A (TSA) and vorinostat (SAHA; suberoylanilide hydroxamic acid), failed to rescue Cd-induced cytotoxicity in PTC22 cells. Therefore, we focused exclusively on BETi in subsequent studies.

**Figure 1.**
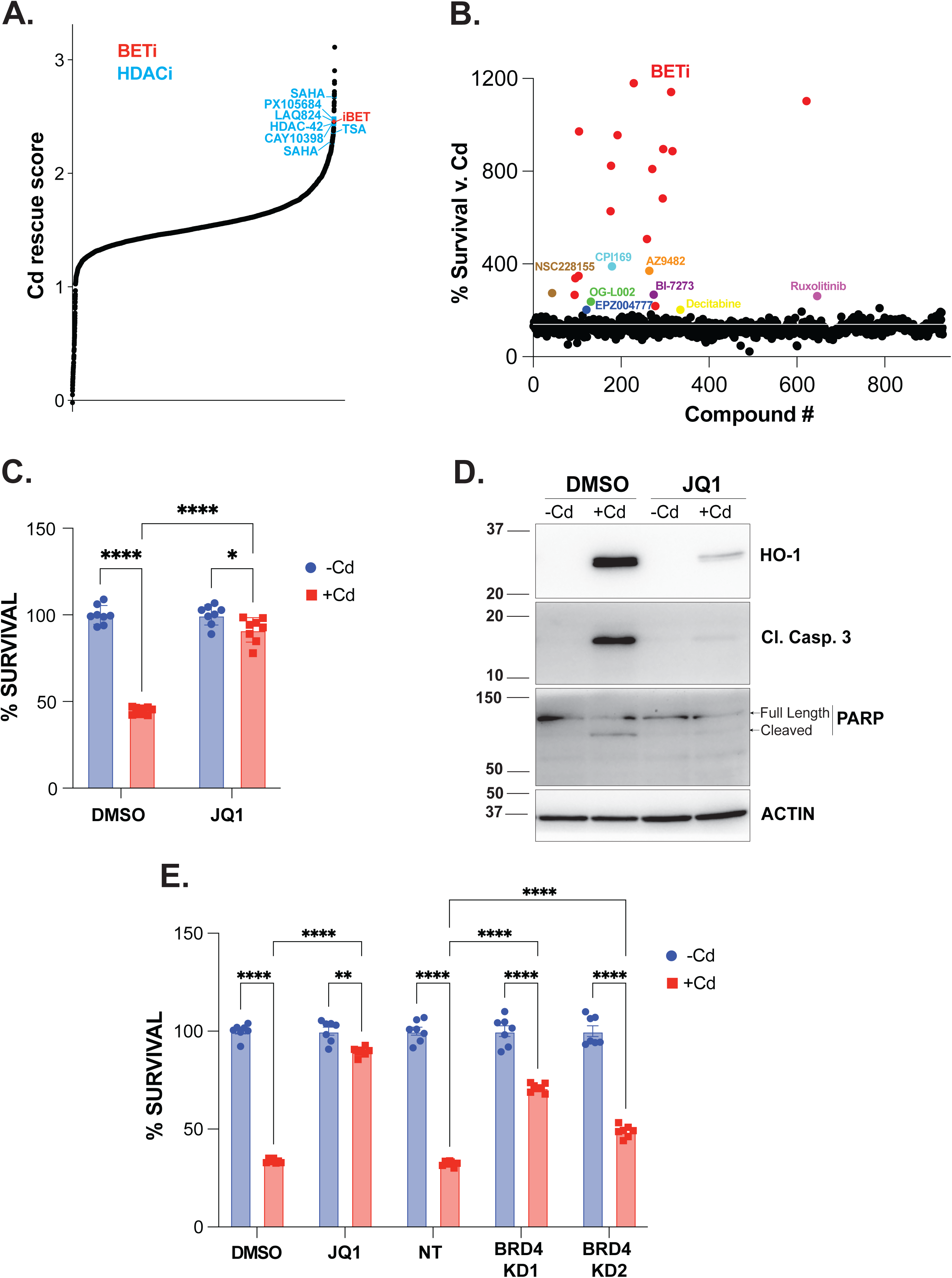
High throughput screening identifies BET inhibitors as suppressors of cellular Cd toxicity. (A) Multiple HDACi and a BETi mitigate Cd cellular toxicity in mouse tail fibroblasts (replotted from Lombard et al.^36^). (B) Screening of a 932-compound epigenetic compound library (TargetMol, L1200) identifies the ability of distinct BETi to mitigate Cd cytotoxicity in PTC22 cells. Data are shown as % survival compared to Cd-alone treated wells. White line represents the cutoff (negative control+3 SD). BETi are shown in red. (C) Viability of PTC22 cells treated with DMSO or 1 μM JQ1, +/- 20 μM CdCl_2_. Data are normalized to the associated control (non-Cd-treated) sample. (D) Increased oxidative stress and apoptosis in PTC22 cells treated with Cd. Whole cell lysates from PTC22 cells treated with Cd, with and without JQ1 co-treatment were immunoblotted for HO-1 (heme oxygenase-1), cleaved caspase 3 and PARP. (E) Viability of NT control and BRD4 knockdown (KD) PTC22 cells treated with +/- 20 μM CdCl_2_. NT control PTC22 cells treated with DMSO and 1 μM JQ1 are used as controls. Cd-treated cells are normalized to the associated control (non-Cd-treated) sample. All statistical testing was performed using two-way ANOVA: (*) p < 0.05, (**) p < 0.01, (***) p < 0.001, (****) p < 0.0001.

To expand on these results, we tested JQ1 (a potent, prototypical BETi) and two orally bioavailable BET inhibitors, mivebresib and alobresib, for their ability to rescue Cd cytotoxicity in PTC22 cells and further confirmed that chemically distinct BETi provided robust protection against acute Cd cytotoxicity (Fig. 1C and Fig. S1A). Likewise, JQ1 conferred resistance to Cd-induced cell death in a human renal PTC line, HK-2 (Fig. S1B). Several studies have shown that Cd exposure triggers ROS generation^22, 37, 38, 39^. To maintain redox balance, cells activate antioxidant defense mechanisms, including induction of heme oxygenase-1 (HO-1)^40^. However, when ROS levels exceed the cell’s antioxidant capacity, oxidative stress occurs, leading to cellular damage and apoptosis^41^. Consistent with published reports, we observed that Cd robustly induced HO-1 expression (Fig. 1D). In agreement with these findings, we detected induction of apoptotic markers, cleavage of PARP and caspase-3 in Cd-treated cells (Fig. 1D). Strikingly, JQ1 co-treatment reversed the induction of HO-1 expression, and the cleavage of PARP and caspase-3, occurring in response to Cd treatment (Fig. 1D).

JQ1 is a general inhibitor of the BET protein family, which includes four members: BRD2, BRD3, BRD4, and BRDT. The best-characterized target of JQ1 is BRD4^42^. To validate results obtained with JQ1, we generated and validated lentiviral dox-inducible shRNAs to knockdown (KD) BRD4 expression. Two out of three shRNAs (sh2 and sh3; KD1 and KD2, respectively) efficiently depleted BRD4 (Fig. S1C). BRD4 depletion partially rescued cell viability following Cd exposure, recapitulating the effects of JQ1 (Fig. 1E). Like JQ1, BRD4 KD also rescued induction of HO-1 occurring in response to Cd treatment (Fig. S8E).

To test whether BETi mitigate the impact of Cd when administered post-Cd exposure, cells were exposed to Cd for 16 hours, inducing a growth defect (Fig. S1D). Cd was then washed out and replaced with media plus JQ1 or DMSO vehicle control. JQ1 rescued impaired proliferation of PTC22 cells previously treated with Cd (Fig. S1E). Taken together, these results suggest that BETi can protect renal epithelial cells from Cd cytotoxicity.

### JQ1 treatment or BRD4 depletion reverts the transcriptional effects of Cd exposure

To gain further mechanistic insight into how BETi confer cellular Cd resistance, we examined global changes in gene expression by bulk RNA-seq, comparing the effects of pharmacologic versus genetic BRD4 inhibition in PTC22 cells with or without Cd exposure (Fig. 2 and Fig. S2). Principal component analysis (PCA) of RNA-seq data revealed tight clustering of biological replicates, indicating high reproducibility within treatment groups. Cd exposure induced marked transcriptomic alterations; however, remarkably these changes were largely superseded by pharmacologic or genetic BRD4 inhibition, as JQ1-treated or BRD4 KD samples clustered more closely regardless of Cd exposure, indicating that BRD4 is a major driver of the global transcriptional reprogramming observed in Cd-exposed cells (Fig. 2A and Fig. S2A). To identify differentially expressed genes (DEGs), a significance threshold of false discovery rate (FDR) ≤ 0.05 and absolute fold-change threshold of ≥1.5 were imposed. A total of 6,006 genes were identified as common DEGs in both Cd-treated control populations (Fig. 2B). Strikingly, among these commonly affected 6,006 DEGs, 2,787/3,768 (74%) of the upregulated and 1,245/2,238 (55.6%) of the downregulated genes were rescued by JQ1 (Fig. 2C, 2E and 2F).

**Figure 2.**
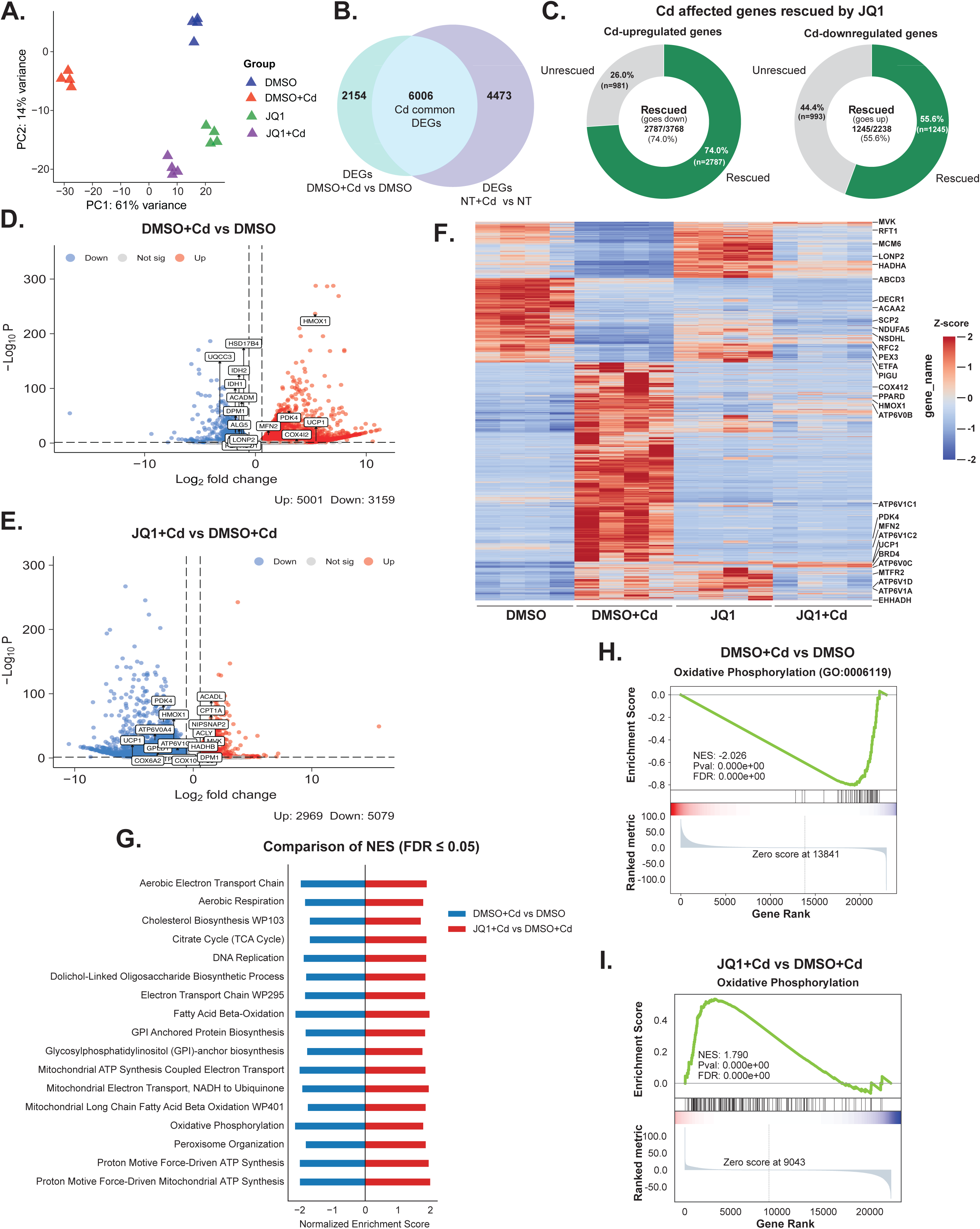
JQ1 treatment rescues the transcriptional effects of Cd treatment. RNA-sequencing (RNA-seq) was performed in PTC22 cells treated with DMSO or 1 μM JQ1, +/- 20 μM CdCl_2_ (n=4 each), and control (NT) or BRD4 Knockdown (BRD4 KD1 and KD2) PTC22 cells treated with +/- 20 μM CdCl_2_ (n=4 each). (A) Principal component analysis (PCA) of RNA-seq data. (B) Venn diagram comparing exclusive and overlapping differentially expressed genes (DEGs) between DMSO+Cd vs DMSO and control NT+Cd vs NT PTC22 cells. (C) Cd affected genes (upregulated and downregulated) rescued by JQ1 treatment. (D-E) Volcano plots showing expression of protein-coding genes in the DMSO+Cd vs DMSO (D) and JQ1+Cd vs DMSO+Cd (E) comparisons, plotted by log_2_ fold-change (x-axis) and -log_10_(p-value) (y-axis). (F) Heatmap showing DEGs following treatment with DMSO, DMSO+Cd, JQ1, and JQ1+Cd. (G) Top enriched hallmark pathways from the indicated comparisons, determined by gene set enrichment analysis (GSEA), NES: normalized enrichment score. All listed pathways were significantly enriched with a false discovery rate (FDR) ≤ 0.05. (H-I) GSEA for DMSO+Cd over DMSO (H) and JQ1+Cd over DMSO+Cd (I) for oxidative phosphorylation, NES: normalized enrichment score.

To elucidate potential mechanisms by which BET inhibition and BRD4 depletion confer protection against Cd, we performed functional analysis of DEGs via GO, KEGG, MSigDB and WikiPathways. Gene set enrichment analysis (GSEA) and pathway over-representation analysis revealed significant dysregulation of metabolic pathways in the Cd-treated cells compared with controls. Among the most significantly downregulated pathways were oxidative phosphorylation (OXPHOS), tricarboxylic acid (TCA) cycle metabolism, fatty acid β-oxidation, and mitochondrial electron transport chain (ETC) function or complex assembly, suggesting that Cd treatment impairs mitochondrial bioenergetics (Fig. S3 and Fig. S4). Notably, most of these pathways were upregulated by JQ1 or BRD4 KD. Side-by-side comparison of these enriched pathways highlighted the rescue of Cd-induced defects in OXPHOS, mitochondrial ETC complex assembly or function, TCA cycle, fatty acid β-oxidation, and peroxisome organization, among others, by JQ1 or BRD4 KD (Fig. 2G and Fig. S2H). GSEA further showed that Cd treatment downregulated the hallmark OXPHOS gene signature (Fig. 2H and Fig. S2I), an effect rescued by JQ1 or BRD4 KD (Fig. 2I and Fig. S2J). In summary, Cd induced alterations in expression of genes involved in mitochondrial function, changes reversed by pharmacologic or genetic BRD4 inhibition.

### JQ1 rescues Cd-driven impaired mitochondrial respiration and metabolic alterations

Our RNA-seq results prompted us to compare mitochondrial function and metabolism of cells treated with Cd with or without JQ1. We subjected PTC22 cells treated with DMSO or JQ1 +/- Cd to a mitochondrial stress test using the Agilent Seahorse Analyzer. Consistent with a prior report^43^, we found that Cd treatment reduced basal respiration, maximal respiration, ATP production rates, and spare respiratory capacity (Fig. 3A and 3B). Remarkably, treatment with JQ1 alleviated these Cd-induced respiratory defects (Fig. 3A and 3B).

**Figure 3.**
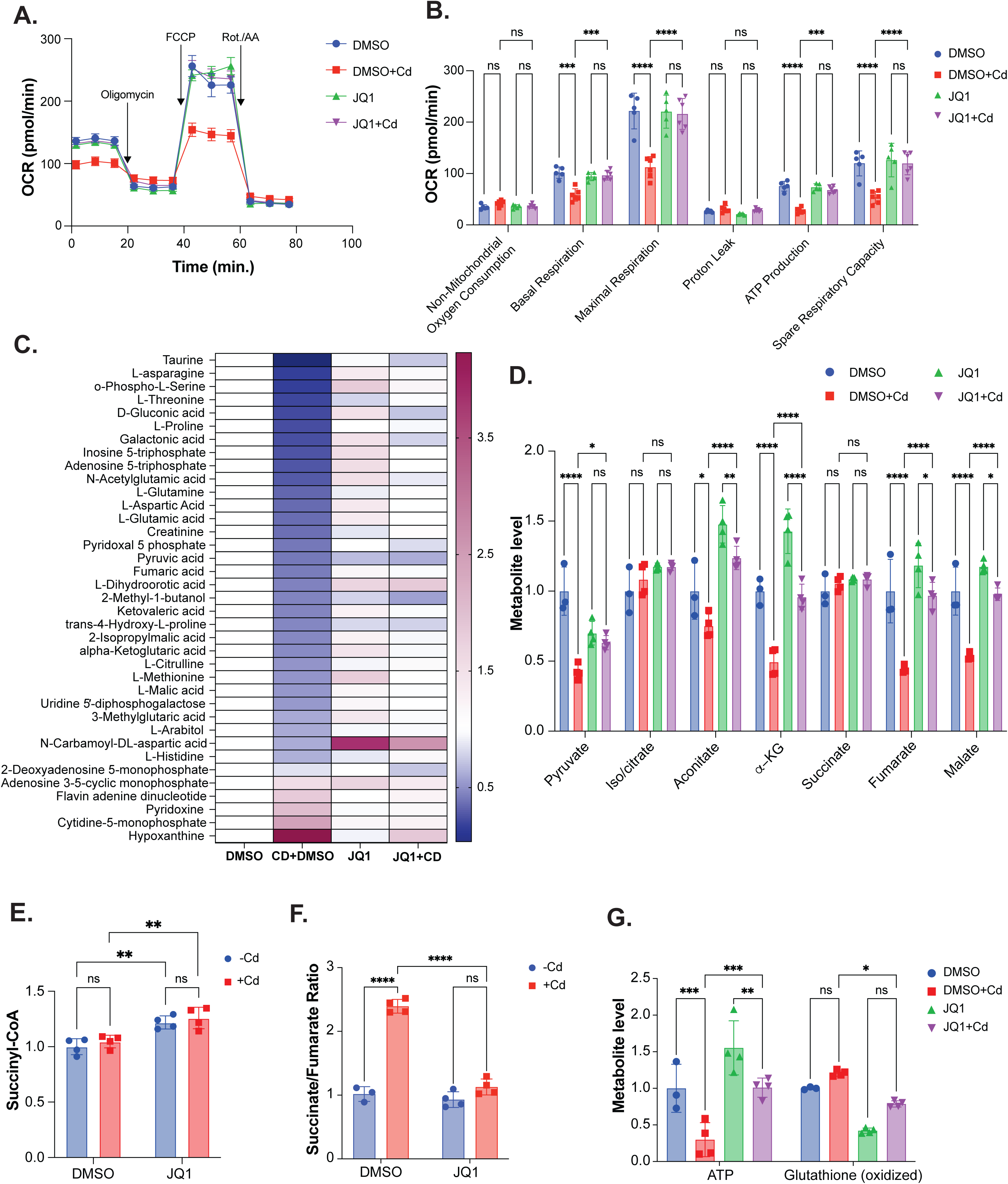
JQ1 rescues Cd-driven impaired mitochondrial respiration and metabolic perturbations. (A-B) Mitochondrial stress test in PTC22 cells following treatment with DMSO or 1 μM JQ1, +/- 20 μM CdCl_2_, using the Agilent Seahorse XF96 pro Analyzer. (A) Real time oxygen consumption rates (OCR; pmol/min). (B) OCR is calculated as non-mitochondrial oxygen consumption, basal respiration, maximal respiration, proton leak, ATP production, spare respiratory capacity. Data are presented as mean ± SEM, n = 5-6 per condition. All rates are normalized to absorbance at λ650 nm with 0.25 scale factor. (C-G) LC-MS/MS-based metabolite profiling in PTC22 cells following treatment with DMSO or 1 μM JQ1, +/- 20 μM CdCl_2_. (C) Heatmap displaying relative metabolite levels in PTC22 cells under different treatment conditions. Data shown as mean value of n=3-4 biological replicates per group. Only metabolites with fold change ≥ 1.5 in DMSO+Cd over DMSO are shown. (D-G) Relative abundance of TCA cycle metabolites (D-E), succinate/fumarate ratio (F), and ATP and oxidized glutathione (G). Statistical significance determined using two-way ANOVA: (ns) non-significant, (*) p < 0.05, (**) p < 0.01, (***) p < 0.001, (****) p < 0.0001.

To gain additional insight into the metabolic effects of Cd, we treated PTC22 cells with DMSO or JQ1 +/- Cd, then performed targeted metabolite quantification by LC-MS/MS. In these studies, we measured levels of 101 metabolites, 87 of which passed rigorous quality control (Fig. S5A). Of these, 37 of 87 metabolites were significantly altered by Cd with fold change ≥ 1.5 (Fig. 3C), and among these changes, 36/37 were significantly reversed by JQ1 (Fig. 3C). Among the measured TCA cycle metabolites, Cd treatment reduced the abundance of nearly all metabolites, with the exception of iso/citrate, succinate and succinyl-CoA (Fig. 3D and 3E). Notably, Cd treatment increased the succinate/fumarate ratio by >2-fold, which was restored by JQ1 co-treatment (Fig. 3F). We speculated that this effect may reflect accumulation of succinate upstream of succinate dehydrogenase (SDH), in the context of reduced SDH activity, a hypothesis we return to subsequently. ATP levels also decreased precipitously in response to Cd treatment but were rescued by JQ1 (Fig. 3G). Conversely, oxidized glutathione levels increased following Cd exposure but were restored by JQ1 (Fig. 3G).

### Reduced SDH activity and expression are drivers of the pathobiology of Cd toxicity

The mitochondrial enzyme complex SDH oxidizes succinate to fumarate concomitant with reduction of ubiquinone. It is composed of four nuclear genome-encoded core subunits (SDHA-D), plus other associated factors. SDH participates in both the TCA cycle and the electron transport chain as complex II (CII). Since our metabolomics profiling suggested that Cd treatment reduces SDH activity, we evaluated mitochondrial respiration in Cd-treated cells in more depth. Using a Seahorse electron flow assay, we observed marked reduction in oxygen consumption rates (OCR) in Cd-treated cells in the presence of the SDH/CII substrate, succinate (Fig. 4A-D). JQ1 treatment or BRD4 KD partially mitigated Cd-induced defects in succinate-driven OCR (Fig. 4A-D). These results implicate SDH/CII as a target of Cd in the context of bioenergetic defects in Cd-treated cells. To further explore this effect, we assessed expression of SDH subunits. Via qRT-PCR and immunoblot, we found that levels of *Sdha-d* mRNAs and SDHA-C proteins decreased in PTC22 cells exposed to Cd, which, with the exception of *Sdhd*, were restored by concomitant JQ1 treatment (Fig. 4E and 4F). In addition, reduced mRNA levels of CII assembly factors *Sdhaf1* and *Sdhaf4* were observed in Cd-exposed PTC22 cells (Fig. S5B and S5C). JQ1 co-treatment restored *Sdhaf1* mRNA levels in Cd-treated PTC22 cells (Fig. S5B). Taken together, these results suggest that BET inhibition preserves CII function in Cd-treated PTC22 cells by attenuating the suppressive effects of Cd on the expression of CII subunit mRNAs or their assembly factors.

**Figure 4.**
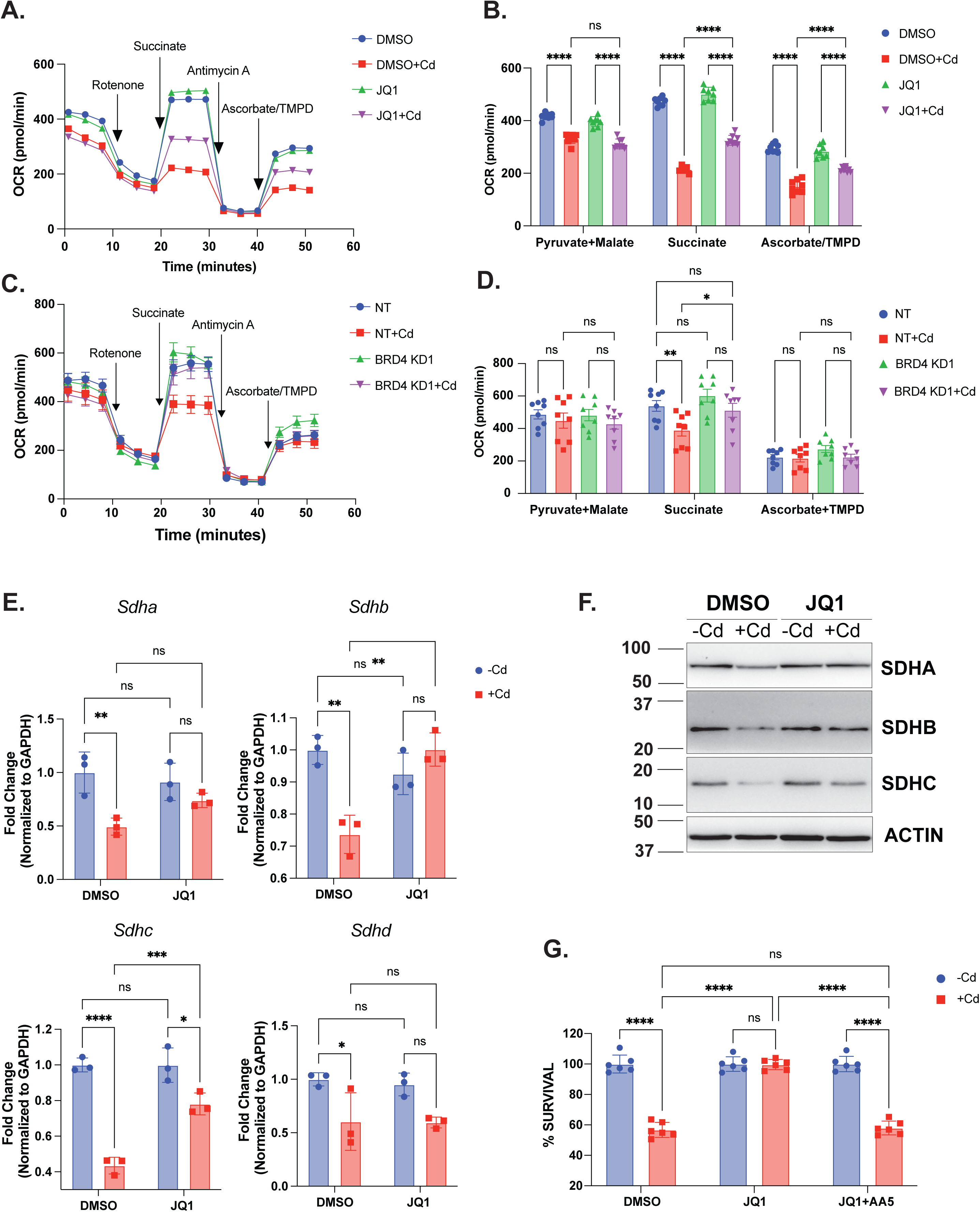
JQ1 rescues Cd-induced reduction of complex II activity and expression. (A-D) Electron flow assay performed using the Agilent Seahorse XFe96 Analyzer to assess electron transport chain (ETC) activity in PTC22 cells treated with DMSO or 1 μM JQ1, +/- 20 μM CdCl_2_, and control (NT) or BRD4 KD PTC22 cells +/- 20 μM CdCl_2_. (A, C) Real time oxygen consumption rates (OCR; pmol/min) in response to different inhibitors and substrates of ETC complexes. (B, D) OCR in response to pyruvate+malate, succinate and ascorbate+TMPD. Data are presented as mean ± SEM, n = 8 each condition. All rates are normalized to relative cell mass from a duplicate plate. (E) qRT-PCR for levels of complex II subunits (*Sdha-d*) in DMSO or 1 μM JQ1, +/- 20 μM CdCl_2_ treated PTC22 cells. Data normalized to *Gapdh*. Data are presented as mean ± SD, n = 3 biological replicates per condition. (F) Immunoblot analysis of DMSO or 1 μM JQ1, +/- 20 μM CdCl_2_ treated PTC22 cells using SDHA-C antibodies. Actin served as a loading control. (G) Viability of PTC22 cells measured using WST-1 after 24 hr of treatment with DMSO or 1 μM JQ1 or 1 μM JQ1+80 nM atpenin A5 (AA5), +/- 20 μM CdCl_2_. Cd-treated cells are normalized to the associated control (non-Cd) sample. All statistical significance determined using two-way ANOVA: (ns) non-significant, (*) p < 0.05, (**) p < 0.01, (***) p < 0.001, (****) p < 0.0001.

These observations prompted us to test whether SDH function was required for JQ1-mediated rescue of Cd cytotoxicity. For this purpose, we used the highly selective and potent SDH inhibitor atpenin A5 (AA5)^44^. At the dose used (80 nM), AA5 showed no toxicity to PTC22 cells (Fig. 4G). Strikingly, AA5 treatment blocked the ability of JQ1 to rescue Cd cytotoxicity (Fig. 4G), implying that intact SDH/CII activity is indispensable for BETi to exert protective effects against Cd cytotoxicity.

### Pyruvate dehydrogenase kinase 4 is a target of Cd

Notably, pyruvate dehydrogenase kinase 4 (PDK4) expression and corresponding phosphorylation of PDHA1 (the E1α subunit of pyruvate dehydrogenase complex) were elevated in response to Cd exposure (Fig. S5D and S5E), associated with reduced acetyl-CoA levels (Fig. 5A). All these defects were mitigated by JQ1. Interestingly, PDK4 inhibition relieved Cd-induced oxidative stress, as evidenced by attenuation of HO-1 levels in PDK4 inhibitor (PDK4-in-1^45^) treated cells (Fig. S6F and S6G). Acetyl-CoA acts as acetyl donor for histone acetyltransferases (HATs) for histone acetylation^26, 27, 46^, and the best-characterized function of BET proteins involves their binding to acetylated histones to regulate gene expression^30, 31, 32^. Therefore, we directly assessed bulk histone acetylation (ac) and ac at specific sites using antibodies directed against H3K9ac, H3K27ac, H4K20ac, and H4Kpolyac (K5, K8, K12, K16 combined) and found that global histone ac, H3K9ac and H3K27ac decreased in response to Cd treatment and were rescued by JQ1 (Fig. 5B, 5C, and Fig. S5F). However, PDK4 inhibition did not rescue cell viability in response to Cd exposure (Fig. S7A), implying that PDK4 induction and its downstream phenotypes are not the major driver of Cd-induced death in PTC22 cells. See supplementary results for further discussion.

**Figure 5.**
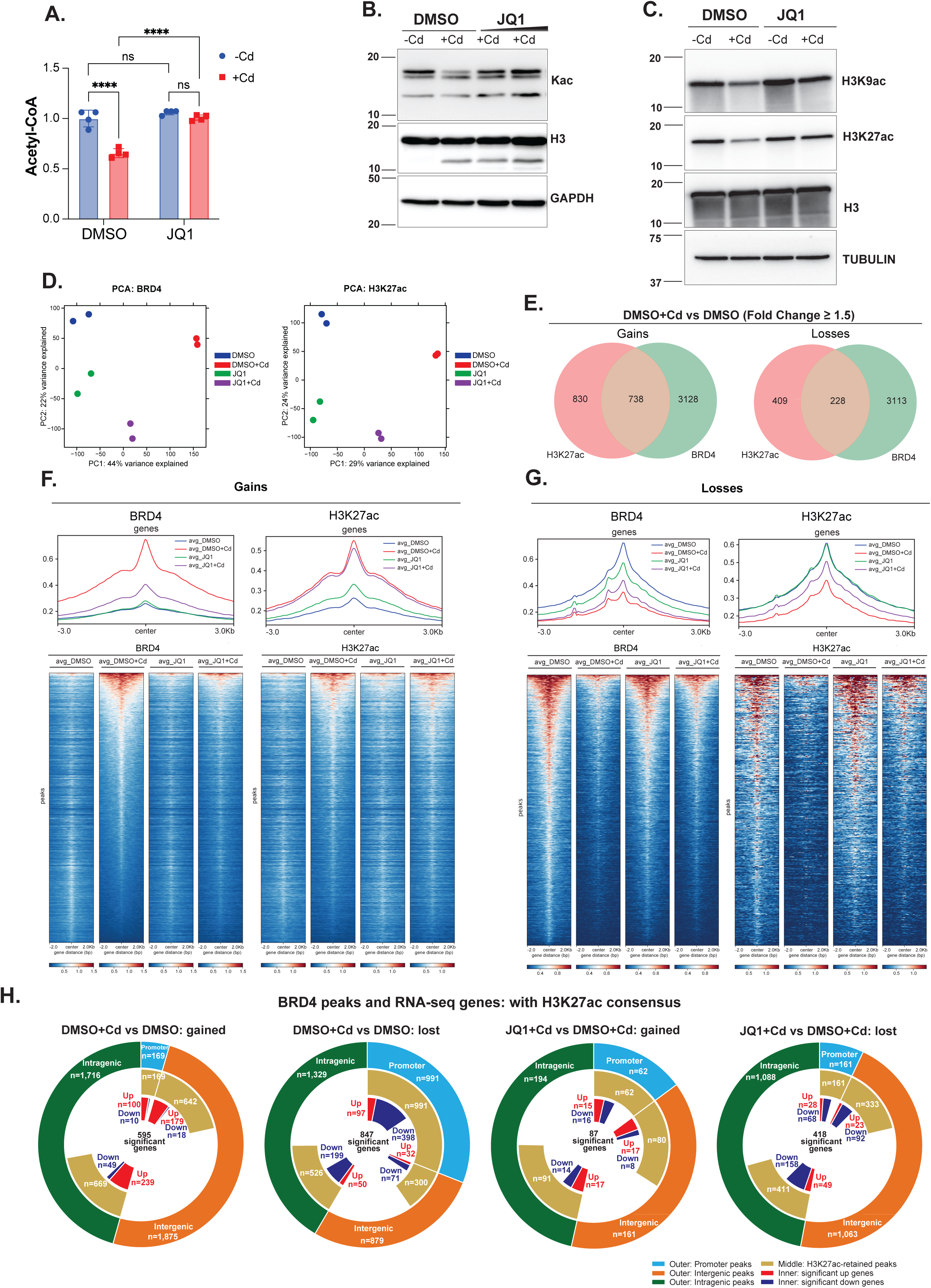
Cd treatment induces redistribution of H3K27ac and BRD4. (A) Relative abundance of acetyl-CoA in DMSO or 1 μM JQ1, +/- 20 μM CdCl_2_ treated PTC22 cells, quantified using LC-MS/MS. Data shown as mean value of n=4 biological replicates per group. (B-C) Immunoblot analysis of DMSO or 1 μM JQ1, +/- 20 μM CdCl_2_ treated PTC22 cells using pan lysine-acetyl (Kac) (B), H3K9ac and H3K27ac (C) antibodies. Total histone H3, GAPDH and tubulin served as loading controls. (D-H) ChIP-seq analysis using BRD4 and H3K27ac antibodies in DMSO or 1 μM JQ1, +/- 20 μM CdCl_2_ treated PTC22 cells. (D) Principal component analysis (PCA). (E) Venn diagrams comparing exclusive and overlapping newly gained or lost peaks (fold change ≥ 1.5) between BRD4 and H3K27ac in Cd-treated cells compared to DMSO control. (F) Density plots and heatmaps exhibiting Cd-induced gains of BRD4 and H3K27ac peaks. JQ1 co-treatment reverted the majority of new BRD4 peaks gained in response to Cd. (G) Density plots and heatmaps highlighting Cd-induced loss of BRD4 and H3K27ac peaks rescued by co-treatment with JQ1. (H) BRD4 peak gains and losses were identified across promoter, intragenic, and intergenic regions and analyzed for their association with differentially expressed genes (DEGs) identified by RNA-seq. For intragenic and intergenic regions, only BRD4 peaks that overlapped with H3K27ac peaks were included in the analysis. Promoter-associated BRD4 peaks were analyzed independently, without requiring overlap with H3K27ac. The inner circles represent significant DEGs (padj ≤ 0.05) associated with promoter, intragenic, or intergenic regions, as determined by RNA-seq. Statistical significance in A determined using two-way ANOVA: (ns) non-significant, (*) p < 0.05, (**) p < 0.01, (***) p < 0.001, (****) p < 0.0001.

### JQ1 mitigates Cd uptake and enhances its sequestration

Our RNA-seq data also reveal that JQ1 mitigates the Cd-induced upregulation of *Slc39a8* (Fig. S8A). *Slc39a8* encodes SLC39A8 (ZIP8), which is an influx transporter for divalent metal ions including Cd^47^. Likewise, we observed that JQ1 further amplifies induction of *Mt1* and *Mt2* expression by Cd (Fig. S8B and S8C). *Mt1* and *Mt2* encode the metallothionein proteins MT1 and MT2, respectively. These cysteine-rich proteins help protect cells from oxidative stress by binding and detoxifying heavy metals like Cd^48^. These observations prompted us to measure intracellular Cd levels in Cd-treated PTC22 cells with or without JQ1. Strikingly, intracellular Cd levels were found to be significantly lower in JQ1 co-treated cells when compared with Cd only treated cells (Fig. S8D). These results suggest that JQ1 may reduce Cd entry and increase its sequestration, lowering free intracellular Cd in addition to mitigating its downstream damaging effects.

### Cd treatment alters chromatin H3K27ac and induces BRD4 redistribution

BRD4 preferentially binds to genomic super-enhancers, which are characterized by enrichment of H3K4me1 and H3K27ac^33, 49, 50, 51^. Notably, we observed reduced bulk levels of H3K27ac in response to Cd treatment, which were rescued by JQ1 (Fig. 5C). To gain further insight into mechanisms underlying BRD4-dependent effects of Cd, we performed ChIP-seq for BRD4 and H3K27ac in PTC22 cells. Principal component analysis (PCA) for either BRD4 or H3K27ac chromatin enrichment demonstrated that Cd-treated cell populations clustered together and were well separated from non-Cd-treated controls in PC1 (Fig. 5D). JQ1 co-treatment partially reverted the BRD4 and H3K27ac patterns of Cd-treated cells towards non-Cd-treated controls. Cd treatment induced many new BRD4 peaks (3,866; Fig. 5E), 738 of which were shared with new H3K27ac peaks (1,568; Fig. 5E), whereas 3,128 peaks were specific to BRD4. Among the new BRD4 peaks induced by Cd, the vast majority (3,823/3,866) were rescued by JQ1 treatment, whereas only 43/3,866 remained resistant to JQ1 (Fig. S9A). Heatmap analysis confirmed increased genomic BRD4 occupancy following Cd treatment and demonstrated that many of these gains were sensitive to JQ1 co-treatment (Fig. 5F).

In addition to inducing new binding sites, Cd treatment resulted in the loss of 3,341 BRD4 peaks and 637 H3K27ac peaks (Fig. 5E). Of these, 228 peaks were shared between BRD4 and H3K27ac, whereas 3,113 lost peaks were specific to BRD4. Most Cd-induced BRD4 peak losses (3,263/3,341) were restored by JQ1 co-treatment, while only 78/3,341 remained resistant to JQ1 (Fig. S9B). Heatmaps further confirmed decreased genomic BRD4 occupancy in response to Cd and the recovery of many of these sites following JQ1 co-treatment (Fig. 5G).

We next sought to characterize gained and lost BRD4 peaks across promoter, intragenic, and intergenic regions in Cd-treated PTC22 cells, and analyzed them for their association with differentially expressed genes (DEGs) identified by RNA-seq (Fig. 5H). For DEG association, intergenic and intragenic BRD4 peaks were required to overlap with H3K27ac regions, whereas promoter peaks were retained independently of H3K27ac. Among 3,341 lost BRD4 peaks, 991 (29.7%) were identified in promoters, 879 (26.3%) in intergenic regions, and 1,329 (39.8%) in intragenic regions. Among 3,866 gained BRD4 peaks, only 169 (4.4%) were identified in promoters, 1,875 (48.5%) in intergenic regions, and 1,716 (44.4%) in intragenic regions. These findings suggest that Cd treatment may promote BRD4 redistribution, with reduced promoter occupancy and increased association with intergenic and intragenic regions. Notably, with JQ1 co-treatment, the majority of Cd-induced gains in BRD4 peaks were suppressed across all regions, whereas most of the lost BRD4 peaks were rescued primarily in promoter regions (Fig. 5H).

In Cd-treated PTC22 cells, promoter-associated BRD4 loss was linked predominantly to downregulated genes (398 downregulated versus 97 upregulated) (Fig. 5H) and was significantly enriched for thermogenesis (FDR = 0.0038), mitochondrial membrane (FDR = 0.0043), and mitochondrial inner membrane (FDR = 0.0043) (Fig. S9E). These gene sets contained respiratory-chain subunits and assembly factors, including *Ndufb7, Ndufb8, Ndufa12, Ndufc2, Ndufs8, Ndufaf1, Cox7c, Cox18, Cox20, C oa3, Atp5g2,* and *Atp5g3*. These findings support an association between promoter BRD4 loss and suppression of the mitochondrial gene program.

Likewise, promoter-associated BRD4 gain was linked predominantly to upregulated genes (100 upregulated versus 10 downregulated) (Fig. 5H) and was significantly enriched for glutathione metabolism (FDR = 0.03), and oxidative stress and redox pathway (FDR = 0.035) (Fig. S9F). These findings suggest that BRD4 contributes to the activation of oxidative stress responses and glutathione-dependent detoxification pathways in response to Cd exposure.

We conclude that Cd induces BRD4 redistribution across chromatin, likely at least in part due to altered chromatin ac (e.g., H3K27ac), resulting in altered BRD4 occupancy at specific loci, and that some of these new BRD4 binding sites represent promoters and enhancers of genes involved in mitochondrial metabolism.

### JQ1 alleviates acute renal toxicity in mice

To evaluate the potential *in vivo* significance of our findings, we focused on acute renal injury induced by Cd. Based on prior literature and our own optimization studies, we first identified 4 mg CdCl_2_ per kg body weight, once daily (qd) for 7 days via intraperitoneal (ip) injection as an effective Cd dose. We measured kidney Cd levels by ICP-MS under these treatment conditions and found that levels were very similar to the upper range levels in an autopsy series of humans who had not been exposed occupationally to Cd and who did not exhibit any overt pathology (reported to be 16.1 +/- 13.3 μg/g, median 14.0, range 0.62-61.3)^52^ (Fig. S10), validating this model as translationally relevant. Using this optimized Cd dosing scheme, two different doses of JQ1 (30 mg/kg/qd and 50 mg/kg/qd) were tested for efficacy in C57BL/6J male mice. In a randomly selected subset of kidneys from these mice, treatment of mice with Cd was associated with robust induction of HO-1, which was mitigated by JQ1 in a dose dependent manner, analogous to our *in vitro* results (Fig. 6A and 6B). We also observed a modest decrease in histone ac levels in kidneys from Cd-treated mice, which was restored by JQ1 (Fig. 6A). Cd dramatically induced urinary KIM-1, a canonical marker of renal injury^53^, but this induction was blunted by co-treatment with JQ1 (Fig. 6C). To assess levels of apoptosis, we stained kidney sections for DNA breaks via TUNEL assay. Cd induced a large increase in TUNEL-positive nuclei, an effect reversed by JQ1 co-treatment (Fig. 6D and 6E). We conclude that JQ1 can mitigate specific molecular markers of acute Cd exposure in the kidney (HO-1), as well as blunt kidney injury (KIM-1) and apoptosis in response to Cd.

**Figure 6.**
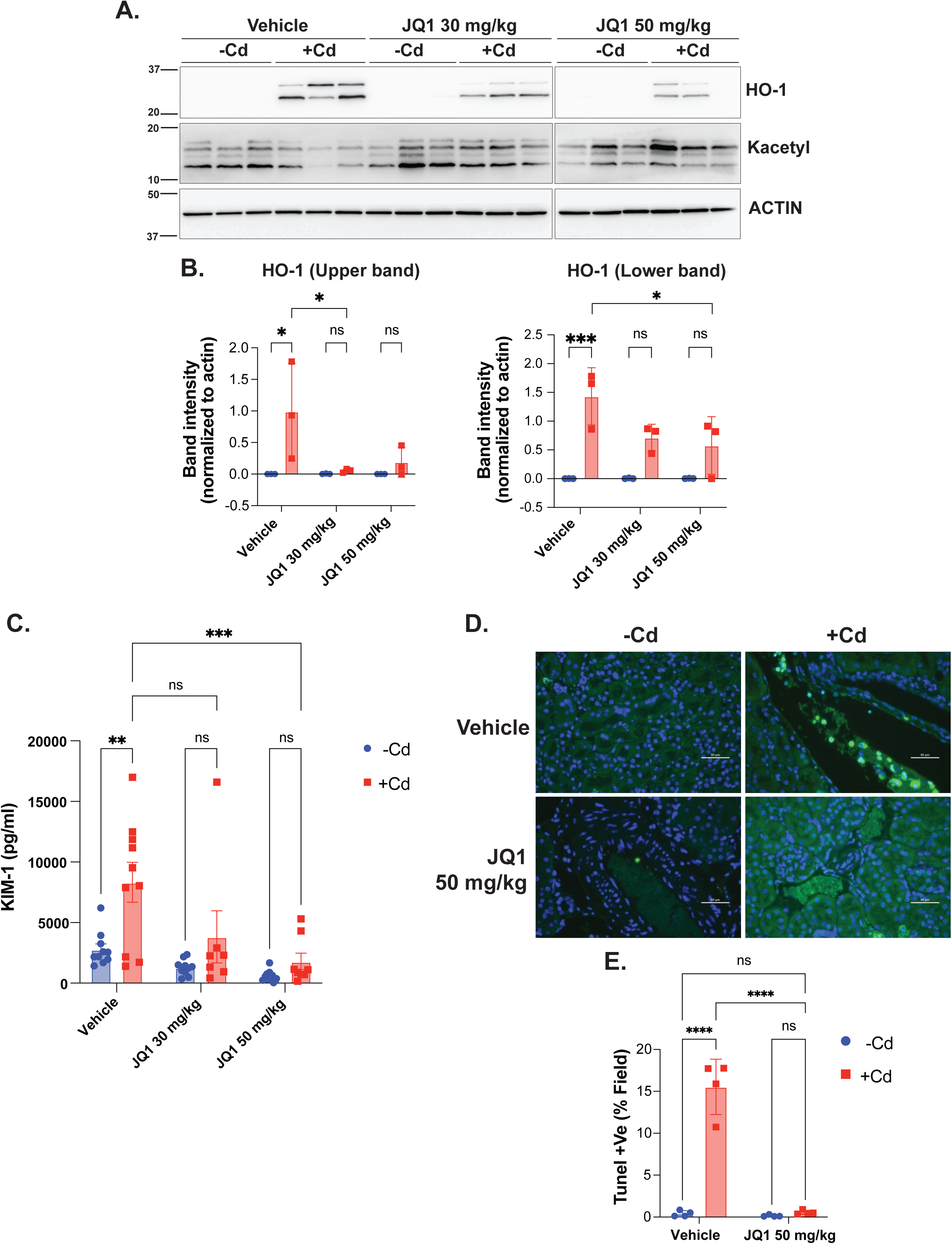
JQ1 co-treatment alleviates acute renal toxicity *in vivo*. C57BL/6J male mice (n=10 per group at study initiation) were treated for one week with CdCl_2_ (4 mg/kg b.w.) +/- two different doses of JQ1 (30 mg/kg b.w. and 50 mg/kg b.w.) via i.p. injection. (A) HO-1 and histone Kac immunoblot in three randomly selected kidneys. (B) Quantification of HO-1 immunoblots by ImageJ. (C) ELISA to quantify the levels of kidney injury marker-1 (KIM-1) in urine samples from these mice (n=7-10 per group). (D) TUNEL staining on four randomly selected kidneys from each group. (E) TUNEL-positive nuclei/total nuclei were quantified in randomly selected 40X cortical fields. Bar graph shows percentage of TUNEL-positive nuclei. Data are presented as mean ± SD. Each dot represents the quantified data from an individual mouse. All statistical significance in this figure determined using two-way ANOVA: (ns) non-significant, (*) p < 0.05, (**) p < 0.01, (***) p < 0.001, (****) p < 0.0001.

## Discussion

Cadmium (Cd) is a widespread environmental and occupational hazard that poses serious risks to human health. Although its harmful effects are well documented, precise molecular mechanisms underlying Cd-induced cytotoxicity remain incompletely defined, and no targeted therapeutic interventions are currently available to treat Cd poisoning. Here, we performed high throughput screening (HTS) to identify small molecules that mitigate acute Cd cytotoxicity in mouse PTCs and identified the ability of BETi to promote cell survival in response to Cd treatment. Consistently, depletion of BRD4, the best-characterized member of the BET family, rescued PTCs from Cd-induced cell death, recapitulating the effects of BETi. Furthermore, JQ1 mitigated Cd-induced renal injury *in vivo*, suppressing markers of oxidative stress and kidney injury, and blunting apoptosis. Mechanistically, Cd induced changes in expression of genes involved in mitochondrial metabolism, and these perturbations were opposed by pharmacologic BET inhibition or genetic BRD4 depletion. Likewise, JQ1 co-treatment or BRD4 KD rescued impaired mitochondrial respiration, alterations in metabolite levels, and depressed electron transport chain activity, including at CII. Cd treatment altered histone acetylation and reshaped the genomic landscape of BRD4, effects reversed by JQ1 treatment. Overall, these results suggest that Cd-induced BRD4 redistribution and altered BRD4 binding at genes involved in mitochondrial metabolism perturb their expression and play a major role in the cytotoxicity of this heavy metal in the kidney.

To our knowledge, this is the first unbiased screening effort to identify compounds mitigating cellular Cd cytotoxicity in mammalian cells. Notably, by elucidating the role of BRD4 in response to Cd exposure, our study provides further insight into the mechanisms underlying Cd cytotoxicity and suggests that interactions between epigenetic regulation and mitochondrial metabolism contribute to Cd’s pathogenicity. While our study was underway, two other research groups reported that JQ1 treatment exerted beneficial effects in rodent models of acute cadmium-induced kidney injury^54, 55, 56^. However, the proposed mechanisms differ from ours, as their work primarily emphasized oxidative stress, autophagy, and inflammation as the key target pathways involved. In the context of renal ischemia–reperfusion injury (IRI), BRD4 activation contributes to tubular epithelial injury, inflammatory signaling, endoplasmic reticulum stress, and maladaptive repair processes that promote progression from acute kidney injury to chronic fibrotic remodeling^57, 58, 59^. BRD4 inhibition has demonstrated promising preclinical efficacy in reducing multiple pathological components of renal IRI^57, 60, 61^. Collectively, these reports and our study suggest that BRD4 may serve as a promising therapeutic target to combat various forms of acute and chronic kidney injury including Cd-induced toxicity.

Although a histone acetylation–independent mechanism has been proposed for BRD4 function in transcriptional regulation^62^, acetylated histones serve as binding sites for some chromatin readers, including BET family proteins, which promote transcription elongation at these regions^30, 31, 32^. Histone ac neutralizes the positive charge on lysine residues, weakening histone–DNA interactions and increasing chromatin accessibility, thereby facilitating transcription^63^. Polyacetylated histone H4 (H4polyac) is reported to be a target for BRD4 and other BET proteins^64, 65^. While we observed no changes in bulk H4Kpolyac in Cd-treated cells by immunoblot, H3K9ac and H3K27ac, marks associated with active gene expression^66^, were reduced. H3K9ac is a general mark for actively expressed genes, while H3K27ac is a mark of active enhancers^67^. Genome-wide analyses have suggested preferential binding of BRD4 to super-enhancers, where BRD4 can either activate or repress gene expression in a context-specific manner^33, 49, 50, 51^. Likewise, our results point to a duality in BRD4 function in Cd-treated PTCs. Although increased BRD4 binding in promoter, intergenic, or intragenic regions is generally associated with increased expression of the corresponding genes, and reduced BRD4 binding is primarily associated with decreased gene expression, a small number of genes exhibit an opposing expression pattern in both cases. Increased BRD4 occupancy upstream of *Pdk4* is associated with increased expression. PDK4 expression was reported to increase in acute kidney injury, and PDK4 inhibition or depletion was shown to improve mitochondrial function and protect against cisplatin-induced apoptosis and ischemia-reperfusion injury in the kidney^68, 69^. In our study, PDK4 inhibition was protective against Cd-induced oxidative stress, as evidenced by repression of HO-1 induction in response to Cd; however, cell death was not rescued, suggesting that PDK4 induction and consequent PDH inhibition do not play dominant roles in promoting loss of cell viability in response to Cd in PTCs.

In PTCs, JQ1 appears to regulate two opposing arms of metal homeostasis to achieve a favorable outcome: the heavy-metal importer SLC39A8 and detoxifying metallothionein (MT) proteins. By reducing SLC39A8 expression, JQ1 limits Cd uptake, while upregulating MT increases Cd sequestration. Thus, JQ1 not only mitigates downstream damage but also reduces the pool of free intracellular Cd. In contrast, our *in vivo* data indicate that JQ1 does not alter intrarenal Cd levels. However, this measurement reflects total kidney Cd, which may be predominantly MT-bound and therefore would not capture a shift from free to sequestered Cd or changes in cell type–specific Cd uptake.

PGC1α is a transcriptional co-activator that interacts with NRF1 to promote mitochondrial biogenesis and bioenergetics^70^. It also interacts with other transcription factors involved in this process, including NRF2/GABPA, PPARα, ERRα, and SP1^70^. One study found that BRD4 suppresses the expression of genes involved in mitochondrial energy production, an effect that may result from competition with PGC1α^71^. BRD4 could affect expression of metabolic genes in response to Cd by competing with PGC1α, NRF1 or other transcription factors upstream of these genes.

Succinate dehydrogenase (SDH) functions in both the TCA cycle and the ETC as complex II (CII), oxidizing succinate to fumarate while concomitantly reducing ubiquinone to ubiquinol^72^. In our studies, Cd impaired SDH/CII-dependent respiration, which was rescued by the genetic or pharmacologic inhibition of BRD4. Notably, genetic or pharmacologic inhibition of BRD4 was shown to rescue bioenergetic defects in cells harboring CI mutations, via enhancing the levels and activity of OXPHOS complexes, in particular CII and CIV^71^. Likewise, in our study BET inhibition alleviated Cd-induced repression of CII subunit expression and rescued bioenergetic defects in Cd-treated cells. Notably, we found that rescue of Cd cytotoxicity by BETi required SDH/CII activity, highlighting the essential contribution of SDH/CII to this mechanism.

Although this study highlights the ability of BETi to rescue mitochondrial function from the effects of Cd, it will be of interest to test whether BETi can maintain mitochondrial activities in the many other pathologic states where impaired mitochondrial function has been implicated. As noted, BETi correct bioenergetic defects in CI mutant cybrid cells^71^. Likewise, environmental factors and pollutants including pesticides (e.g., paraquat and rotenone), the neurotoxin (1-methyl-4-phenyl-1,2,3,6-tetrahydropyridine), and other heavy metals (e.g., mercury) are all widely recognized mitochondrial toxins^73^. Testing the ability of BETi to provide protection against these mitochondrial toxins warrants further investigation. Likewise, in many cancers, mitochondrial function is “reprogrammed” to allow unrestricted proliferation and promote other malignant properties^74^. Frequently, part of this reprogramming entails increased aerobic glycolysis, the so-called Warburg effect. It is tempting to speculate that some of the anti-neoplastic activity of BETi may result from their ability to enhance mitochondrial activities under conditions of metabolic stress, such as in hypoxic regions of solid tumors.

## Materials and Methods

Additional details provided in the supplementary material.

### Cell Culture

Mouse renal epithelial cell line PTC22 (generously provided by Dr. Gregory R. Dressler, University of Michigan) was cultured in DMEM without sodium pyruvate (Gibco # 11965), supplemented with 100 units/mL penicillin, 100 µg/mL streptomycin and 10% heat-inactivated FBS at 37°C, in a humidified chamber containing 5% CO_2_. See supplemental methods for additional cell line and more details.

### RNA-seq analysis

PTC22 cells were treated for 24 hours with either DMSO or 1 μM JQ1 with +/- 20 μM CdCl_2_ (for BETi) or only with +/- 20 μM CdCl_2_ (for BRD4-KD) in 5% CO_2_ at 37°C. After treatment, cells were collected in TRIzol Reagent (Life Technologies #15596018). RNA extraction, library generation and sequencing were performed by the Novogene. Please refer to supplementary material for further details.

### Seahorse mitochondrial stress test and electron flow assay

Mitochondrial stress tests to measure oxygen consumption rates (OCR) as a readout of mitochondrial respiration, and electron flow assay to measure the activity of electron transport chain, were performed on PTC22 cells under various treatment conditions using the Agilent Seahorse Analyzer as described in detail in supplementary methods.

### Metabolomics profiling including Succinyl-CoA and Acetyl-CoA measurements

Agilent 1290 ultrahigh-performance liquid chromatography (UHPLC) and a 6495C Triple Quadrupole (QqQ) mass spectrometer were employed to detect metabolite levels in PTC22 cells, treated for 24 hours with either DMSO or 1 μM JQ1 with +/- 20 μM CdCl_2_. Please refer to supplemental material for detailed methods of harvesting, data acquisition and analysis.

### ChIP-seq

Chromatin immunoprecipitation (ChIP) was performed using the SimpleChIP Enzymatic Chromatin IP Kit (Cell Signaling Technology # 9003) following the manufacturer’s instructions, except that the cells were treated with ChIP Cross-link Gold reagent (Hologic Diagenode, Cat # C01019027) for 30 min at room temperature to enhance protein-protein cross-linking and washed twice with PBS prior to treatment with 1% formaldehyde to crosslink protein to DNA. For immunoprecipitation, 10 µg of fragmented chromatin was incubated with antibodies against BRD4 or H3K27ac (S. Table 1) overnight at 4°C. Two percent of fragmented chromatin was used as input. After reversal of the crosslinking, DNA was purified using spin columns. Library generation and sequencing were performed at the Onco-Genomics Shared Resources (OGSR) of the Sylvester Comprehensive Cancer Center at the University of Miami. Please refer to supplementary material for further details.

### In vivo model

To investigate the impact of JQ1 on Cd-induced nephrotoxicity, 8 weeks old (25-28 g) C57BL/6J male mice (Jackson Laboratory, Strain #:000664) were treated with vehicle, CdCl_2_ (4 mg/kg/day) and JQ1 (30 mg/kg/day or 50 mg/kg/day) separately or combined. Following the treatments urine was collected for KIM-1 measurements, mice were humanely euthanized to harvest both kidneys. The left kidneys were pulverized in liquid nitrogen and processed for assessment of Cd levels and immunoblot analysis. The right kidneys were processed for histological and immunohistochemistry analyses. Please refer to supplementary material for more details.

## Quantification and statistical analysis

Statistical analyses were conducted using GraphPad Prism 11. Multiple-group comparisons were analyzed using two-way ANOVA followed by Tukey’s correction for multiple comparisons. For analysis of two groups, Welch’s t-test was used. A p-valu*e* of less than 0.05 was considered statistically significant. Details of statistical analysis applied to each experiment can be found in the figure legends.

## Acknowledgments

The authors thank Drs. Anupam Agarwal, Alberto Caban-Martinez, Alessia Fornoni, Erin Kobetz, Richard Miller, Lluis Morey, Pere Puigserver, Delia Shelton, and Ramin Shiekhattar as well as the members of the Lombard Lab for helpful discussions; and Dr. Gregory R. Dressler (University of Michigan) for providing the PTC22 cell line. Research reported in this publication was performed in part at the Molecular Therapeutics Shared Resource (MTSR, RRID: SCR_022892), the Onco-Genomics Shared Resource (OGSR, RRID: SCR_022502), and the Cancer Modeling Shared Resource (CMSR, RRID: SCR_022891) of the SCCC at the University of Miami, which is supported by the National Cancer Institute (NCI) of the National Institutes of Health (NIH) under award number P30CA240139. The content is solely the responsibility of the authors and does not necessarily represent the official views of the NIH.

## Author Contributions

SK, AHG, FE, DPG, MES, GML, FB, KK, NKD, YS, CAL, EAF, YZ, and DBL performed experiments and/or analyzed data. SK and DBL interpreted data and wrote the manuscript. SK made the figures. DBL supervised the overall design and study interpretation.

## Ethics approval

All mice were housed at the Biomedical Science Research Building (University of Michigan). All vertebrate animal experiments were approved by and performed in accordance with the regulations of the University Committee on Use and Care of Animals (University of Michigan).

## Data Availability

All data associated with this study are presented in the paper or the supplementary materials. ChIP-seq raw data and differential peak call files have been uploaded to the Gene Expression Omnibus under accession number GSE334450. RNA-seq data have been deposited in the Gene Expression Omnibus under accession number GSE334561. Source data are provided with this paper.

## Declaration of Generative AI and AI-Assisted Technologies in the Writing Process

During the preparation of this work, the authors used **Claude Opus 5 (Anthropic, 2026)** in order to proofread the manuscript for grammar, spelling, and clarity. After using this tool/service, the authors reviewed and edited the content as needed and take full responsibility for the content of the publication.

## Supplementary Figure Legends

**Figure S1. Distinct BETi mitigate Cd cytotoxicity in kidney proximal tubule cells, related to Figure 1**. (A) Viability of PTC22 cells measured via WST-1 after 24 hr of treatment with DMSO or distinct BETi (1 μM JQ1, 1 μM mivebresib, 1 μM alobresib) +/- 20 μM CdCl_2_. (B) Viability of HK-2 cells measured via IncuCyte after 48hr of treatment with DMSO or 0.25 μM JQ1, +/- 10 μM CdCl_2_. Cd-treated cells normalized to the associated control (non-Cd-treated) sample in both panels; A and B. (C) Immunoblot showing knockdown of BRD4 in sh2 and sh3 (KD1 and KD2 respectively) in PTC22 cells following doxycycline treatment. (D) PTC22 cells were incubated +/- 6 μM CdCl_2_ for 16 hours. (E) Cd-treated group (from panel D) was subsequently treated with either DMSO or 0.25 μM JQ1 for 24 hours. Cell growth in panels D and E was monitored via Incucyte. Plots show the average confluency of each group over the indicated time course. All statistical significance in this figure determined using two-way ANOVA: (ns) non-significant, (*) p < 0.05, (**) p < 0.01, (***) p < 0.001, (****) p < 0.0001.

**Figure S2. BRD4 depletion reverts transcriptional effects of Cd in PTC22 cells, related to Figure 2**. RNA-sequencing (RNA-seq) was performed in PTC22 cells treated with DMSO or 1 μM JQ1, +/- 20 μM CdCl_2_ (n=4 each), and control (NT) or BRD4 Knockdown (BRD4 KD1 and KD2) PTC22 cells +/- 20 μM CdCl_2_ (n=4 each). (A) Principal component analysis (PCA) of RNA-seq data for NT control and BRD4 KDs PTC22 cells. (B-C) Pie chart showing number of Cd affected genes rescued by BRD4 KDs. (D-F) Volcano plots visualizing changes in all protein coding genes in the NT+Cd v. NT (D), BRD4 KD1+Cd v. NT+Cd (E) and BRD4 KD2+Cd v. NT+Cd (F) comparisons, plotted by log_2_ fold-change (x-axis) and -log_10_(p-value) (y-axis). (G) Heatmap showing DEGs between treatment conditions; NT, NT+Cd, BRD4 KD1, BRD4 KD1+Cd, BRD4 KD2, BRD4 KD2+Cd. (H) Top enriched hallmark pathways from the indicated comparisons, determined by gene set enrichment analysis (GSEA), NES: normalized enrichment score. All listed pathways were significantly enriched with FDR ≤ 0.05. (I-J) GSEA for NT+Cd v. NT (I) and BRD4 KD1+Cd v. NT+Cd (J) for OXPHOS, NES: normalized enrichment score.

**Figure S3. Enriched hallmark pathways, related to Figure 2**. Enriched hallmark pathways among all libraries from the indicated comparisons, determined by gene set enrichment analysis (GSEA). All listed pathways were significantly enriched with FDR ≤ 0.05.

**Figure S4. Enriched hallmark pathways, related to Figure S2.** Enriched hallmark pathways among all libraries from the indicated comparisons, determined by gene set enrichment analysis (GSEA). All listed pathways were significantly enriched with FDR ≤ 0.05.

**Figure S5. Cd treatment alters metabolite levels and expression of complex II assembly factors and PDK4 in PTC22 cells, related to Figures 3 and 4**. (A) LC-MS/MS-based metabolite profiling of DMSO or 1 μM JQ1, +/- 20 μM CdCl_2_ treated PTC22 cells. Heatmap of relative metabolite levels in PTC22 under different treatment conditions. Data shown as mean value of n=3-4 biological replicates per group. All metabolites that passed quality control are quantified and plotted. (B-C) Decreased expression of complex II assembly factors (*Sdhaf1* and *Sdhaf4*) mRNA following Cd exposure. JQ1 co-treatment rescues *Sdhaf1* expression (RNA-seq; TPM=transcripts per million). (D) Increased expression of *Pdk4* mRNA following Cd exposure is blunted by JQ1 co-treatment (RNA-seq; TPM=transcripts per million). (E) Immunoblot analysis showing that JQ1 blunts increased PDK4 levels and increased S232 phosphorylation of PDHA1 in Cd-treated PTC22 cells. (F) Immunoblot analysis showing unchanged H4K20ac and H4Kpolyac in PTC22 cells treated as indicated. All statistical significance in this figure was determined using two-way ANOVA. Significance markers: (ns) non-significant, (*) p < 0.05, (**) p < 0.01, (***) p < 0.001, (****) p < 0.0001.

**Figure S6. PDK4 inhibition restores Cd-induced increase in S232 phosphorylation of PDHA1 and reduces oxidative stress in PTC22 cells, related to Figure S5.** Immunoblot analysis of PTC22 cells treated for 24 hours with DMSO or 1 μM JQ1 or 20 μM PDK4 inhibitor (PDK4-in-1), +/- 20 μM CdCl_2_. (A) Immunoblot analysis using PDK4 and phospho-PDHA1 antibodies indicated. Total PDHA1 and vinculin serve as loading controls. (B-E) ImageJ quantification of immunoblots in panel A. (F) HO-1, cleaved caspase 3 and PARP immunoblot. Vinculin serves as a loading control. (G-I) ImageJ quantification of immunoblots in panel F. (J) Immunoblot analysis of H3K9ac and H3K27ac levels. Total histone H3 and vinculin served as loading controls. (K-L) ImageJ quantification of immunoblots in panel J. All graphs show the average of three independent experiments. All statistical significance determined using two-way ANOVA: (ns) non-significant, (*) p < 0.05, (**) p < 0.01, (***) p < 0.001, (****) p < 0.0001.

**Figure S7. PDK4 inhibition does not rescue survival or mitochondrial respiratory function in Cd-treated PTC22 cells, related to Figure S5. (A)** Viability of PTC22 cells measured using WST-1 after 24 hr of treatment with DMSO or 1 μM JQ1 or 20 μM PDK4 inhibitor (PDK4-in-1), +/- 20 μM CdCl_2_. (B-C) Mitochondrial stress test in PTC22 cells following treatment with DMSO or 1 μM JQ1 or 20 μM PDK4 inhibitor (PDK4-in-1), +/- 20 μM CdCl_2_, using the Agilent Seahorse XF96 pro Analyzer. (B) Real time oxygen consumption rates (OCR; pmol/min). (C) OCR is calculated as non-mitochondrial oxygen consumption, basal respiration, maximal respiration, proton leak, ATP production, spare respiratory capacity. Data are presented as mean ± SEM, n = 7-8 each condition. All rates are normalized to 10,000 cells each condition. All statistical significance was determined using two-way ANOVA: (ns) non-significant, (*) p < 0.05, (**) p < 0.01, (***) p < 0.001, (****) p < 0.0001.

**Figure S8. Cd treatment induces expression of metal ion transporter (SLC39A8), metal binding proteins (Metallothionein-1 and Metallothionein-2), and MYC in PTC22 cells.** (A) Increased expression of *Slc39a8* mRNA following Cd exposure is blunted by JQ1 co-treatment (RNA-seq; TPM=transcripts per million). (B-C) Increased expression of *Mt1* (B) and *Mt2* (C) mRNAs following Cd exposure is further increased by JQ1 co-treatment (RNA-seq; TPM=transcripts per million). (D) Increased intracellular Cd levels following Cd exposure were reduced by JQ1 co-treatment. (E) Immunoblot of MYC, SDHA and HO-1 in PTC22 cells treated as indicated. (F) Viability of PTC22 cells measured using WST-1 after 24 hr of treatment with DMSO or 1 μM JQ1 or 0.8-12.8 μM of MYC inhibitor (MYCi361), +/- 20 μM CdCl_2_. Cd-treated cells are normalized to the associated control (non-Cd) sample. Statistical significance in panel D was determined using Welch’s t-test. All other statistical significance in this figure was determined using two-way ANOVA. Significance markers: (ns) non-significant, (*) p < 0.05, (**) p < 0.01, (***) p < 0.001, (****) p < 0.0001.

**Figure S9. JQ1 treatment reverts Cd-induced BRD4 chromatin binding in PTC22 cells, related to Figure 5**. (A-D) Rescue of Cd-induced gains or loss of BRD4 and H3K27ac peaks by JQ1. (A) Among 3,866 newly gained BRD4 peaks in DMSO+Cd vs DMSO treated cells, 3,823 peaks (98.9%) were rescued in JQ1 treated cells. (B) Among 3,341 lost BRD4 peaks in DMSO+Cd vs DMSO treated cells, 3,263 peaks (97.7%) were rescued in JQ1 treated cells. (C) Among 1,568 newly gained H3K27ac peaks in DMSO+Cd vs DMSO treated cells, 1,436 peaks (91.6%) were rescued in JQ1 treated cells. (D) Among 637 lost H3K27ac peaks in DMSO+Cd vs DMSO treated cells, 620 peaks (97.3%) were rescued in JQ1 treated cells. (E) Enriched hallmark pathways of downregulated genes associated with reduced BRD4 binding at promoters in the Cd-treated PTC22 cells compared to DMSO control, FDR ≤ 0.05. (F) Enriched hallmark pathways of upregulated genes associated with increased BRD4 binding at promoters in the Cd-treated PTC22 cells compared to DMSO control, FDR ≤ 0.05. (G) Representative signal tracks for *Pdk4* gene and upstream region exhibiting increased BRD4 occupancy near and upstream of promoter region after Cd treatment, reversed by JQ1 co-treatment.

**Figure S10. JQ1 treatment has no effects on intrarenal Cd accumulation, related to Figure 6**. Inductively coupled plasma mass spectrometry-based quantification of Cd concentrations in kidneys from Cd and/or JQ1 treated mice. Statistical significance was determined using two-way ANOVA. Significance markers: (ns) non-significant, (****) p < 0.0001.

## Supplemental Results

### JQ1 treatment or BRD4 depletion reverts the transcriptional effects of Cd exposure

DEG analysis following Cd treatment identified 8,160 genes with altered expression (5,001 up and 3,159 down) compared to DMSO treated PTC22 cells (vehicle control for JQ1 treatment) (Fig. 2B, 2D and 2F). Similarly, Cd treatment induced differential expression of 10,479 genes (6,419 up and 4,060 down) in NT shRNA expressing cells (control for BRD4 KD) (Fig. 2B, and Fig. S2D and S2G). A total of 6,006 genes were identified as common DEGs in both Cd-treated control populations (Fig. 2B); 3,768 genes were upregulated and 2,238 genes were downregulated in response to Cd. BRD4 KD1 rescued 2,435/3,768 (64.6%) of the upregulated and 1,356/2,238 (60.6%) of the downregulated genes (Fig. S2B, S2E and S2G). Likewise, BRD4 KD2 rescued 1,548/3,768 (41.1%) of the upregulated and 826/2,238 (36.9%) of the downregulated genes (Fig. S2C, S2F and S2G).

### Pyruvate dehydrogenase kinase 4 is a target of Cd

We noted that our RNA-seq studies revealed an ∼8-fold increase in *Pdk4* (pyruvate dehydrogenase kinase 4) expression in response to Cd exposure, an effect blunted by JQ1 treatment (Fig. S5D). We confirmed these results via immunoblotting using anti-PDK4 antibody (Fig. S5E). We then specifically assessed BRD4 occupancy upstream of *Pdk4*. We found that BRD4 occupancy increased following Cd exposure but declined in response to JQ1 co-treatment (Fig. S9G).

PDK4 is one of four kinases that phosphorylate the E1α subunit (PDHA1) of the pyruvate dehydrogenase complex (PDC) to inhibit its activity^75^. PDC catalyzes the oxidative decarboxylation of pyruvate into acetyl-CoA^76^. Consistently, increased E1α phosphorylation (Fig. S5E) and reduced acetyl-CoA levels (Fig. 5A) were observed in Cd-treated cells, both of which were restored by JQ1 treatment (Fig. 5A and Fig. S5E). Acetyl-CoA acts as acetyl donor for histone acetyltransferases (HATs) to acetylate histones^26, 27, 46^, and the best-characterized function of BET proteins involves their binding to acetylated histones to regulate gene expression^30, 31, 32^. Therefore, we directly assessed bulk histone acetylation (ac) and ac at specific sites using antibodies directed against H3K9ac, H3K27ac, H4K20ac and H4Kpolyac (K5, K8, K12, K16 combined) and found that bulk histone ac, H3K9ac and H3K27ac decreased in response to Cd treatment but were rescued by JQ1 (Fig. 5B, 5C, and Fig. S5F).

To test whether increased PDK4 expression plays a role in Cd-induced metabolic dysfunction, we treated cells with Cd in the presence of the PDK4 inhibitor, PDK4-in-1 (compound 8c)^45^. As expected, similar to JQ1, treatment with PDK4-in-1 abrogated the Cd-induced increase in PDHA1 phosphorylation at S232 (Figs. S6A and S6B). Additionally, PDK4-in-1 modestly decreased PDHA1 phosphorylation at S293 and S300 (Figs. S6A, S6C and S6D). Notably, PDK4 inhibition also relieved Cd-induced oxidative stress, as evidenced by attenuation of HO-1 levels in PDK4-in-1 treated cells (Fig. S6F and S6G). However, PDK4 inhibition did not rescue cell viability (Fig. S7A), mitochondrial respiration (Figs. S7B and S7C), apoptosis (Fig. S6F, S6H and S6I), or reduced histone ac (Fig. S6J, S6K and S6L) in the presence of Cd, indicating that PDK4 induction is not the dominant mediator of Cd-induced toxicity in PTC22 cells.

### JQ1 rescues Cd-induced upregulation of MYC in PTC22 cells

Cd is a known carcinogen, and Cd exposure causes induction of several proto-oncogenes including c-Myc^77, 78^. JQ1-mediated BET inhibition diminishes c-Myc expression and consequently downregulates Myc-driven genes in multiple myeloma cells^79^. Therefore, we assessed c-Myc protein levels in cells subject to Cd treatment, with JQ1 or BRD4 KD. In agreement with published reports, Cd treatment dramatically induced Myc expression, which was blunted by either JQ1 treatment or BRD4 KD (Fig. S8E). However, Myc inhibition using a specific and potent Myc inhibitor, MYCi361^80^, failed to rescue PTC22 cells from Cd-driven loss of viability (Fig. S8F), suggesting that Myc does not play a major role in Cd cytotoxicity in PTC22 cells.

### Rescue of Cd-induced gained and lost BRD4 peaks by JQ1

Among the new BRD4 peaks induced by Cd, the vast majority (3,823/3,866) were rescued by JQ1 treatment, whereas only 43/3,866 remained resistant to JQ1 (Fig. S9A). Of the rescued peaks, 3,197/3,823 exhibited a reversed fold change in JQ1+Cd versus DMSO+Cd, while 3,724/3,823 were no longer aligned in the same direction in JQ1+Cd versus JQ1 when compared with DMSO+Cd vs DMSO, and 3,098 satisfied both criteria. Similarly, JQ1 treatment rescued 1,436/1,568 Cd-induced H3K27ac peaks, while 132/1,568 remained resistant (Fig. S9C). Among the rescued H3K27ac peaks, 866/1,568 showed a reversed fold change in JQ1+Cd versus DMSO+Cd; 1,364/1,568 were no longer aligned in the same direction in JQ1+Cd versus JQ1; and 794 met both criteria.

In addition to inducing new binding sites, Cd treatment resulted in the loss of 3,341 BRD4 peaks and 637 H3K27ac peaks (Fig. 5E). Of these, 228 peaks were shared between BRD4 and H3K27ac, whereas 3,113 lost peaks were specific to BRD4. Most Cd-induced BRD4 peak losses (3,263/3,341) were restored by JQ1 co-treatment, while only 78/3,341 remained resistant to JQ1 (Fig. S9B). Among the rescued BRD4 peaks, 1,076/3,341 displayed a reversed fold change in JQ1+Cd versus DMSO+Cd, 3,235/3,341 were no longer aligned in the same direction in JQ1+Cd versus JQ1, and 1,048 met both criteria. Likewise, JQ1 restored 620/637 lost H3K27ac peaks, whereas 17/637 remained resistant (Fig. S9D). Of the rescued H3K27ac peaks, 235/637 exhibited a reversed fold change in JQ1+Cd versus DMSO+Cd, 609/637 were no longer aligned in the same direction in JQ1+Cd versus JQ1, and 224 fulfilled both criteria.

## Supplementary materials and Methods

### Cell Culture

Mouse renal epithelial cell line PTC22 was generously provided by Dr. Gregory R. Dressler (University of Michigan). PTC22 is an immortalized proximal tubule cell (PTC) line generated by introducing a temperature-sensitive SV40 allele into primary mouse PTCs at the permissive temperature. Cells were then cultured at the nonpermissive temperature, 37°C, in a humidified chamber containing 5% CO_2_. Cells were grown in DMEM without sodium pyruvate (Gibco # 11965), supplemented with 100 units/mL penicillin, 100 µg/mL streptomycin and 10% heat-inactivated FBS. HK-2 (Human Kidney 2; PTC line derived from normal human kidney) cells were obtained from the ATCC (CRL-2190) and cultured at 37°C in a humidified chamber containing 5% CO_2_ in keratinocyte serum free medium (K-SFM), supplemented with 0.05 mg/mL of bovine pituitary extract (BPE) and 5 ng/mL of human recombinant epidermal growth factor (EGF). K-SFM, BPE and EGF are all components of the keratinocyte SFM kit (Gibco # 17005042). Both cell lines were routinely confirmed to be free of mycoplasma contamination.

### High throughput screening

A 932-compound epigenetic library (TargetMol, Cat # L1200) was screened to identify small molecules that rescue Cd cytotoxicity in PTC22 cells. On day 1, 1 x 10^3^ PTC22 cells were seeded per well in white 384-well tissue culture plates (Nunc™, cat # 164610) in complete growth medium and incubated overnight at 37°C in a 5% humidified CO_2_ incubator. On day 2, CdCl_2_ (Millipore Sigma # 202908; final conc. 20 μM), and DMSO (final conc. 0.1%) or test compounds (final conc. 1 μM with 0.1% DMSO) in duplicates were added. Plates were then incubated for 72 hours. On day 5, cell viability was measured via ATP quantification using the Cell Titer-Glo viability assay (Promega, cat # G7570). Hits were defined as compounds rescuing cell death greater than the DMSO control mean plus or minus 3 standard deviations. Plates were considered valid if the Z’-factor was ≥ 0.5.

### Lentiviral transduction

Lentiviral plasmid Tet-pLKO-puro^81^ (a gift from Dmitri Wiederschain; Addgene # 21915; RRID: Addgene_21915), carrying doxycycline-inducible shRNAs (see S. Table 2), was used to generate lentiviral particles at the University of Michigan Vector Core. Lentiviral transduction was carried out in the presence of 8 µg/mL polybrene in complete growth medium. 24 hours after transduction, virus containing medium was removed, cells were briefly rinsed with 1X PBS and fresh virus free complete growth medium was added. 48 hours after the transduction, 2 µg/mL of puromycin in complete growth medium was added to select for positive transductants. Stable transductants were obtained after 2 days of puromycin treatment. Successful knockdowns were achieved by treating stable transductants with 100 ng/mL of doxycycline for 96 hours, followed by immunoblot.

### Assessment of cellular growth

To assess the effect of BETi (JQ1 # 11187, mivebresib # 21033, alobresib # 30726, all from Cayman Chemical) treatment or BRD4 KD on cell growth in the presence of CdCl_2_ (Millipore Sigma # 202908), 1 x 10^4^ PTC22 cells were plated and incubated overnight in 100 µL per well in 96-well microplates. Following incubation, medium was replaced with fresh medium containing either DMSO or BETi (1 μM JQ1, 1 μM mivebresib, 1 μM alobresib) +/- 20 μM CdCl_2_ (for BETi treatment) or only +/- 20 μM CdCl_2_ (for BRD4-KD) and incubated for 24 hours.

To assess the effect of atpenin A5 (Cayman Chemical # 11898), MYCi361 (MedChemExpress # HY-129600) or PDK4-in-1 (MedChemExpress # HY-135954), PTC22 were plated and incubated as above for 24 hours with DMSO or 1 μM JQ1 or 1 μM JQ1 with 80 nM atpenin A5 or 20 μM PDK4-in-1 or 0.8 μM-12.8 μM MYCi361, all with or without 20 μM CdCl_2_.

Relative cell masses of all treatment groups were then assessed using WST-1 Cell Proliferation Reagent (Takara # MK400) per manufacturer’s instructions. After addition of WST-1, plates were incubated at 37°C for 1 hour before reading the optical density at λ450 nm.

To assess the effects of JQ1 and CdCl_2_ in HK-2 cells, 1 x 10^4^ cells per well were plated in 96-well microplates and incubated as above with DMSO or 0.25 μM JQ1 +/- 10 μM CdCl_2_ for 48 hours. Cell growth was monitored using the IncuCyte® SX5 live cell imaging and analysis system (Sartorius).

To assess the effect of JQ1 treatment on CdCl_2_ pre-treated PTC22 cells, 5 x 10^3^ cells were incubated with or without 6 μM CdCl_2_ for 16 hours. CdCl_2_ exposed cells were then treated with either DMSO or 0.25 μM JQ1 for 24 hours. Cell growth was monitored using the IncuCyte® SX5 live cell imaging and analysis system (Sartorius).

### Immunoblotting

Cells were harvested by trypsinization and centrifugation (5 min, 200 x g, 4°C) and washed with PBS. Flash frozen kidneys were pulverized using mortar and pestle in liquid nitrogen. Cell pellets and pulverized kidney samples were resuspended in RIPA buffer (50 mM Tris-HCL pH 7.4, 150 mM NaCl, 1% NP-40, 0.5% Na-deoxycholate, 0.1% SDS, 2 mM EDTA, 50 mM NaF) supplemented with protease and phosphatase inhibitors (Roche # 11836170001 and 4906837001, respectively), 10 mM nicotinamide (NAM), and 1 μM trichostatin A (TSA). Samples were sonicated for 60 seconds on ice, then spun down at 4°C for 10 minutes at 15,000 x g, and the supernatants were collected for protein quantification using a DC Protein Assay (Bio-Rad # 5000112). Samples were mixed with Laemmli buffer (62.5 mM Tris pH 6.8, 2% SDS, 10% glycerol, 5% β-mercaptoethanol, 1% bromophenol blue) and boiled for 10 min., resolved by SDS-PAGE, and transferred to PVDF membrane overnight at 4°C using a Bio-Rad Criterion system. Membranes were stained with Ponceau S to assess protein loading and then blocked using 5% milk in TBST (TBS containing 0.1% Tween-20) at room temperature. Primary antibodies were diluted in 5% BSA in TBST and incubated with the blot overnight at 4°C on a rocker. Secondary incubation was performed at room temperature for 1 hour using either mouse or rabbit secondary antibodies (Jackson ImmunoResearch 115-035-062 or 111-035-045) diluted 1:10000 in 5% milk in TBST. For detection, blots were immersed in a western chemiluminescent HRP substrate (Millipore P90720) and imaged using the GE ImageQuant LAS 4000 or Cytiva Amersham ImageQuant 800. Primary antibodies used in this study are listed in S. Table 1.

### Isolation of total RNA

After treatments, total RNA was extracted from cultured PTC22 cells using TRIzol reagent (Life Technologies #15596018). To remove any contaminating genomic DNA, extracted RNA was treated with RNase-free DNase I (Roche # 04716728001) for 1 hour at 37°C, according to the manufacturer’s instructions. DNase I treated RNA was further purified by phenol:chloroform extraction.

### RNA-seq analysis

PTC22 cells were treated for 24 hours with either DMSO or 1 μM JQ1 with +/- 20 μM CdCl_2_ (for BETi) or only with +/- 20 μM CdCl_2_ (for BRD4-KD) in 5% CO_2_ at 37°C. After treatment, cells were collected in TRIzol Reagent (Life Technologies #15596018). RNA extraction, library generation and sequencing were performed by Novogene. Briefly, messenger RNA was purified from total RNA using poly-T oligo-attached magnetic beads. After fragmentation, the first strand cDNA was synthesized using random hexamer primers followed by the second strand cDNA synthesis. The library was ready after end repair, A-tailing, adapter ligation, size selection, amplification, and purification. The library was checked with Qubit and real-time PCR for quantification and with bioanalyzer for size distribution detection. Quantified libraries were pooled and sequenced on Illumina NovaSeq 6000.

Raw FASTQ paired reads were trimmed by adapter and quality using Trim Galore (version 0.6.10), with parameter “--2colour 20” for quality trimming. Trimmed paired reads were mapped to the transcriptome mm10/GRCm38 GENCODE vM25 with Kallisto (0.51.0). Differentially expressed genes (DEGs) were identified using the R package DESeq2 (v1.42.1). Genes with an adjusted p-value ≤ 0.05 were considered significant. Among these, genes with a positive fold change ≥ 1.5 were classified as upregulated, whereas those with a negative fold change ≤ -1.5 were classified as downregulated. Enrichment analysis was done with the gseapy python package (1.1.2). Genes were considered rescued from Cd if they were significant (p-adjusted ≤ 0.05) and inverted sign in log2 fold change between comparisons DMSO+Cd vs DMSO and JQ1+Cd vs DMSO+Cd or NT+Cd vs NT and BRD4 KD+Cd vs NT+Cd.

### qRT-PCR

cDNA was generated from DNase I treated total RNA using MultiScribe Reverse Transcriptase (Applied Biosystems High-Capacity cDNA Reverse Transcription Kit with RNase inhibitor # 4374966) per the manufacturer’s instructions. qPCR was performed with PowerUp SYBR Green Master Mix (Applied Biosystems # A25742), in an Applied Biosystems Step One Plus Real-Time PCR Machine. Data acquisition was performed using the manufacturer’s software, and data analysis was performed using a ^ΔΔ^CT approach. The primers used for qPCR are listed in S. Table 2.

### Seahorse Mitochondrial stress test

To measure oxygen consumption rates (OCR) as a readout of mitochondrial respiration, mitochondrial stress tests were performed per the manufacturer’s instructions. Briefly, 2 x 10^4^ PTC22 cells per well were plated in complete growth media in 96-well Seahorse microplates. Following overnight incubation at 5% CO_2_ at 37°C, cells were treated with either DMSO or 1 μM JQ1 or 20 μM PDK4-in-1 with +/- 20 μM CdCl_2_ for 24 hours in 5% CO_2_ at 37°C. After the treatments, cells were washed twice, incubated in a non-CO_2_ incubator at 37°C, and analyzed in XF assay media (non-buffered DMEM containing 10 mM glucose and 2 mM L-glutamine, pH 7.4) at 37°C, under basal conditions and in response to 2 μM oligomycin (Sigma # O4876), 2 μM carbonyl cyanide-4-(trifluoromethoxy)phenylhydrazone (FCCP) (Sigma # C2920) and 0.5 μM rotenone (Sigma # R8875)/0.5 μM antimycin A (Sigma # A8674). Data were analyzed by the Seahorse XF Cell Mito Stress Test Report Generator. Oxygen consumption rate (OCR) (pmol O_2_/min) values were normalized to the OD_650_ (for protein content) or the cell number as indicated in corresponding figure legends.

### Seahorse electron flow assay

To measure the activity of electron transport chain, electron flow assay was performed using the Agilent Seahorse Analyzer. Briefly, 2 x 10^4^ PTC22 cells were plated in complete growth media into each well of a 96-well Seahorse microplate. Following overnight incubation at 5% CO_2_ at 37°C, cells were treated for 24 hours with either DMSO or 1 μM JQ1 with +/- 20 μM CdCl_2_ (for BETi) or with +/- 20 μM CdCl_2_ alone (for BRD4 KD) in 5% CO_2_ at 37°C. After treatment, cells were washed once and analyzed immediately (without any incubation at 37°C in non-CO_2_ environment) in 1X assay media (1 X MAS buffer (220 mM mannitol, 70 mM sucrose, 10 mM KH_2_PO_4_, 5 mM MgCl_2_, 2 mM HEPES, 1 mM EGTA, and 0.2% fatty acid free BSA, pH 7.4) supplemented with 4 mM ADP, 1 nM XF-PMP, 1 μM FCCP, 10 mM pyruvate, and 1 mM malate), at 37°C, under basal conditions and in response to 2 μM rotenone (Sigma # R8875), 10 mM succinate, 4 μM antimycin A (Sigma # A8674), and 10 mM Ascorbate + 0.1 mM TMPD. For the instrument settings, equilibration step was omitted and mix, wait, and measure times used were 0.5 min., 0.5 min., and 2 min., respectively. Oxygen consumption rate (OCR) (pmol O_2_/min) values were normalized to the total cell mass quantified from a duplicate plate that was plated and treated identically to the electron flow assay plate.

### Metabolomics Profiling

2 x 10^6^ PTC22 cells per 10 cm dish were plated in complete growth medium (n=4 plates for metabolites, n=1 plate for protein quantification and normalization) and incubated overnight in 5% CO_2_ incubator at 37°C. PTC22 cells were then treated for 22 hours with DMSO or 1 µM JQ1, +/- 20 µM CdCl_2_. Two hours prior to harvesting cells for metabolite extraction, the media were replaced with fresh media containing DMSO or 1 µM JQ1, +/- 20 µM CdCl_2_. For harvest, the media was completely aspirated at room temperature, and plates were placed on a 45° slope for 5-10 sec to allow aspiration of residual media. Four ml of ice-cold 80% acetonitrile (MilliporeSigma, cat # AX0156) per dish on dry ice was then added. All dishes were then transferred to -80°C. One replicate in the DMSO-treated group was lost during harvest; therefore, the DMSO group had only three replicates. Cells in 80% acetonitrile were then scraped and transferred to 15 mL conical tubes followed by centrifugation for 10 min. at 4°C at 4,000 x g. The volume of supernatant collected from each sample was adjusted according to the protein content measured from the cell pellets of the parallel plates. Adjusted supernatants were dried using a SpeedVac Vacuum Concentrator (Labconco, CentriVap). Dried materials were reconstituted in 50 µL of LCMS grade water and analyzed by LC-MS. Agilent 1290 ultrahigh-performance liquid chromatography (UHPLC) and a 6495C Triple Quadrupole (QqQ) mass spectrometer were employed to detect metabolite levels. Agilent Masshunter acquisition software 10.1 was used to acquire data. The following method parameters were used for reverse phase chromatography: 2 µL injection volume, 0.250 mL/min flow, UHPLC Guard (P.N.821725-907) and Agilent Zorbax Extend-C18 column (P.N. 759700902), 35.0 °C column temperature, Solvent A (LCMS grade water with 3% LCMS grade methanol, 10 mM Tributylamine (TBA), and 15 mM glacial acetic acid) and solvent C (LCMS grade methanol with 10 mM Tributylamine (TBA), and 15 mM glacial acetic acid) for chromatographic separation, and solvent D (100% LCMS grade acetonitrile) for column wash. The following gradient was used: 100% A with 0.250 mL/Min flow at 0 to 2.5 min, 80% A and 20% C with 0.250 mL/Min flow at 7.5 min, 55% A and 45% C with 0.250 mL/Min flow at 13 min, 1% A and 99% C with 0.250 mL/min flow at 20 min, 1% A and 99% C with 0.250 mL/min flow at 24 min, 1% A and 99% D with 0.250 mL/min flow at 24.05 min, 1% A and 99% D with 0.250 mL/min flow at 27 min, 1% A and 99% D with 0.800 mL/min flow at 27.5 min, 1% A and 99% D with 0.800 mL/min flow at 31.35 min, 1% A and 99% D with 0.600 mL/min flow at 31.5 min,100% A with 0.400 mL/min flow at 32.25 min, 100% A with 0.400 mL/min flow at 39.9 min, 100% A with 0.250 mL/min flow at 40 min. The QqQ was run in dynamic multiple reaction monitoring (dMRM) with the following parameters: negative electrospray ionization, 500 ms cycle time, 150°C gas temperature with 13 L/min flow, nebulizer at 45 psi, 325°C of sheath gas temperature with 12 L/min flow, 2000 V of capillary and 500 V of nozzle voltage. The relative abundance in each sample was quantified by using Agilent Quantitative software 10.1.

### Succinyl-CoA and Acetyl-CoA measurements

PTC22 cells were plated and treated with DMSO or 1 µM JQ1, +/- 20 µM CdCl_2_ for 24 hours, as described for metabolite profiling. After treatment, media were completely removed as described above and 1 mL of ice-cold 10% TCA was added per plate. Cells were then scraped using a cell scraper and the cell suspension was transferred to 1.5 mL tubes. Samples were then sonicated (6 x 10 s pulses, with 20 s off intervals) using a probe tip sonicator (Fisherbrand Model FB120 Sonic Dismembrator, 1/8-inch probe) followed by centrifugation at 17,000 x g for 10 min at 4°C. Supernatants were transferred to fresh 1.5 mL tubes and used for analyte extraction using 1 mL volume capacity 10 mg/30 cc Oasis HLB solid phase extraction columns. Columns were washed with 1 mL of LC-MS grade methanol followed by equilibration with 1 mL of LC-MS grade water. Equilibrated columns were loaded with the supernatant from samples, and the supernatant was pulled through to waste. Column desalting was performed with 1 mL of LC-MS grade water. Elution was performed with 1 mL of methanol containing 25 mM ammonium acetate into the 1.5 mL tubes to recover the eluted fraction. Eluates were evaporated to dryness using the SpeedVac followed by re-suspension in 12 μL of 5% (w/v) 5-sulfosalicylic acid in water. Samples were then mixed with acetonitrile (80% final concentration). Finally, reconstituted samples were analyzed by LC-MS.

Metabolite separation and detection were performed using an Agilent 1290 Infinity II Ultra-High-Performance Liquid Chromatography (UHPLC) system coupled to an Agilent 6495C QqQ mass spectrometer. Data acquisition was performed using Agilent MassHunter Acquisition Software (version 12.1). Chromatographic separation was achieved using a HILIC-based method with an Agilent Poroshell 120 HILIC-Z column (2.7 µm, 2.1 × 150 mm; P/N 683775-924) maintained at 15.0 °C. The mobile phase consisted of (A) LC-MS-grade water containing 20 mM ammonium acetate and (B) LC-MS-grade acetonitrile (100%). A sample injection volume of 2 µL was used at a flow rate of 0.400 mL/min. The following gradient program was applied: 10% A (0–1 min), linear ramp to 22% A (8 min), 40% A (12 min), and 90% A (15 min), followed by re-equilibration to 10% A (18–19 min). The flow rate was briefly increased to 0.500 mL/min from 19.1 to 22 min to facilitate column washing, then returned to 0.400 mL/min from 22.1 to 23 min for re-equilibration. Total run time was 23 min. Mass spectrometric detection was performed in positive electrospray ionization (ESI+) mode using multiple reaction monitoring (MRM). The following source parameters were applied: capillary voltage, 3,000 V; gas temperature, 200 °C; drying gas flow rate, 14 L/min; nebulizer pressure, 40 psi; sheath gas temperature, 375 °C; sheath gas flow rate, 12 L/min; and MRM dwell time, 80 ms. Relative quantification of individual metabolites was performed using Agilent MassHunter Quantitative Analysis Software (version 12.1). Data were normalized to the protein content measured from the cell pellets of the parallel plates in each group.

### ChIP-seq

Chromatin immunoprecipitation (ChIP) was performed in PTC22 cells treated for 24 hours with DMSO or 1 µM JQ1, +/- 20 µM CdCl_2_ using the SimpleChIP Enzymatic Chromatin IP Kit (Cell Signaling Technology # 9003) following the manufacturer’s instructions, except that the cells were treated with ChIP Cross-link Gold reagent (Hologic Diagenode, Cat # C01019027) for 30 min at room temperature to enhance protein-protein cross-linking, and washed twice with PBS prior to treatment with 1% formaldehyde to crosslink protein to DNA. For immunoprecipitation, 10 µg of fragmented chromatin was incubated with antibodies against BRD4 or H3K27ac (S. Table 1) overnight at 4°C. Two percent of fragmented chromatin was used as input. After reversal of the crosslinking, DNA was purified using spin columns. Library generation and sequencing were performed at the Onco-Genomics Shared Resources (OGSR) of the Sylvester Comprehensive Cancer Center at the University of Miami.

Briefly, ChIP-seq libraries were prepared using the KAPA HyperPrep Kit (Roche, Cat # 07962363001). Immunoprecipitated (IP) DNA fragments were quantified and qualitatively assessed on the ThermoFisher Qubit Fluorometer using High Sensitivity DNA (Invitrogen™, Cat # Q32855) and Agilent Femto Pulse Ultra Sensitivity NGS kits (Agilent, Part # FP-1101-0275), respectively. Input of DNA fragments was between 1.2 ng and 20 ng depending on IP yield, and 20 ng for input controls. The HyperPrep kit was used for end repair, A-tailing and adapter ligation followed by PCR amplification. Finished libraries were quantified and qualitatively assessed on the ThermoFisher Qubit Fluorometer using High Sensitivity DNA (Cat #Q32855) and Agilent Fragment Analyzer High Sensitivity NGS kits (Agilent, Part # DNF-474-0500) prior to normalization and pooling in preparation for sequencing. Pooled libraries were sequenced using paired-end 150 base pair chemistry on an Illumina NovaSeq X Plus instrument. Targeted average sequencing depth for ChIP-seq broad peak was 30 million reads per library.

Raw FASTQ paired reads were trimmed by adapter and quality using Trim Galore (version 0.6.10), with parameter “--2colour 20” for quality trimming. Trimmed paired reads were mapped to the genome mm10 (GENCODE release) using STAR (version 2.7.11b). Removal of ENCODE blacklist regions was performed using bedtools (version 2.31.1) intersect. We ran Samtools (version 1.6) to sort and index BAM files and Picard MarkDuplicates to remove duplicate reads. BAM files were indexed with Samtools. The filtered BAM files were used for peak calling with MACS3 (version 3.0.1), with input BAM as the control for each called peak (using the “-c” flag).

Differentially bound peaks (DBP) were obtained from DiffBind (version 3.12.0), filtered by absolute fold change ≥ 1.5. DBPs were annotated with HOMER annotatePeaks. Bigwig files, pooled by replicates and normalized by CPM, were obtained by running the deeptools (version 3.5.5) bamCoverage command followed by bigwigAverage with default parameters. Heatmap and density plots were obtained by running deeptools using bigwig files previously described and promoter regions extracted from DBP annotated peaks. Significant BRD4 peaks (meeting the 1.5-fold DiffBind cutoff) were classified as promoter, intergenic, or intragenic regions, and assigned to their nearest genes using HOMER peak annotation. H3K27ac consensus regions were generated by importing MACS peak calls from two replicates per condition into DiffBind, constructing replicate-consensus peaksets by condition (onlyConsensus=TRUE), and counting reads across the resulting consensus peak universe. Intergenic and intragenic BRD4 peaks were required to overlap these H3K27ac regions, whereas promoter peaks were retained independently of H3K27ac. Nearest genes showing significant expression changes (padj < 0.05) were separated by expression direction and analyzed with Enrichr. For each DMSO+Cd vs DMSO reference peak set, a peak was counted as rescued by JQ1 if it either overlapped an opposite-direction peak in JQ1+Cd vs DMSO+Cd (i.e., the peak gained in Cd-treated cells was lost with JQ1 co-treatment) or no longer overlapped a same direction peak in JQ1+Cd vs JQ1 (i.e., peak gained in Cd was not still gained in JQ1+Cd vs JQ1). We considered any fold change value for the opposite-direction peaks in JQ1+Cd vs DMSO+Cd. The total peaks in the plot are depicted as the full DMSO+Cd vs DMSO gained or lost peak set.

### In vivo model

To investigate the impact of JQ1 on Cd-induced nephrotoxicity, 8-week-old (25-28 g) C57BL/6J male mice (Jackson Laboratory, Strain #:000664) were treated with vehicle, CdCl_2_ alone, JQ1 alone, and CdCl_2_ + JQ1. Mice were maintained on a 12:12 hour light:dark cycle with *ad libitum* access to food and water. Mice were randomly divided into 6 groups (10 mice/group): control group (10% (2-Hydroxypropyl)-β-cyclodextrin + DMSO), Cd group (4 mg/kg/day CdCl_2_ in 10% (2-Hydroxypropyl)-β-cyclodextrin + DMSO), 30 JQ1 group (30 mg/kg/day JQ1 in DMSO + 10% (2-Hydroxypropyl)-β-cyclodextrin), Cd + 30 JQ1 group (4 mg/kg/day CdCl_2_ in 10% (2-Hydroxypropyl)-β-cyclodextrin + 30 mg/kg/day JQ1 in DMSO), 50 JQ1 group (50 mg/kg/day JQ1 in DMSO + 10% (2-Hydroxypropyl)-β-cyclodextrin), and Cd + 50 JQ1 group (4 mg/kg/day CdCl_2_ in 10% (2-Hydroxypropyl)-β-cyclodextrin + 50 mg/kg/day JQ1 in DMSO). Mice in each group were injected intraperitoneally with the corresponding formulation once per day for 7 days. Three mice in the Cd + 30 JQ1 group and two mice in the Cd + 50 JQ1 group died before the study endpoint and could not be included in the analysis. All surviving animals were included in further analysis. 16 h after the last injection, mice in each group were housed separately for 8 h to collect urine for KIM-1 measurements. 24 h following the last injection, mice were humanely euthanized and both kidneys were harvested. The left kidneys were pulverized in liquid nitrogen and processed for assessment of Cd levels and immunoblot analysis. The right kidneys were processed for histological and immunohistochemistry analyses. All mice were housed at the Biomedical Science Research Building (University of Michigan). All vertebrate animal experiments were approved by and performed in accordance with the regulations of the University Committee on Use and Care of Animals (University of Michigan).

### KIM-1 ELISA

Levels of the mouse kidney injury marker-1 (KIM-1) were quantified in urine samples using the mouse TIM-1/KIM-1/HAVCR Quantikine ELISA Kit (R&D Systems, Catalog # MKM100) per manufacturer’s instructions.

### TUNEL staining

TUNEL staining on four randomly selected kidneys from each treatment group was performed by the Cancer Modeling Shared Resource (CMSR) at the University of Miami using Click-iT Plus TUNEL Assay Kit for in situ apoptosis detection with Alexa Fluor 488 (Thermo Fisher Scientific # C10617) per manufacturer’s instructions. TUNEL-positive nuclei/total nuclei were quantified in randomly selected cortical fields by ImageJ.

### Inductively coupled plasma mass spectrometry (ICP-MS) based metal analysis

To quantify Cd levels, samples (cell pellets and kidney tissues) were weighed and dried. Dried samples were digested with 2 mL/g wet weight nitric acid (Trace metal grade; Fisher) for 24 hours at room temperature (RT), followed by treatment with 1 mL/g wet weight hydrogen peroxide (Trace metal grade; Fisher) for another 24 hours at RT. Samples were diluted with ultrapure water (Trace metal grade; VWR Chemicals ARISTAR^®^ULTRA) followed by ICP-MS (Perkin Elmer Nexion 2000) using 50 ppb Bismuth as internal standard.

---

**Supplementary Table 1.** List of Antibodies.

| **Antibody** | **Source** | **Identifier** |
|---|---|---|
| Mouse monoclonal anti-HO-1 (Hmox1) | Thermo Fisher Scientific | Cat # MA1-112<br>RRID: AB_2536823 |
| Rabbit monoclonal anti-Cleaved Caspase-3 | Cell Signaling Technology | Cat # 9664<br>RRID: AB_2070042 |
| Rabbit polyclonal anti-PARP | Cell Signaling Technology | Cat # 9542<br>RRID: AB_2160739 |
| Rabbit monoclonal anti-c-MYC | Cell Signaling Technology | Cat # 5605<br>RRID: AB_1903938 |
| Rabbit polyclonal anti-acetylated lysine | Cell Signaling Technology | Cat # 9441<br>RRID: AB_331805 |
| Rabbit monoclonal anti-H3K9ac | Cell Signaling Technology | Cat # 9649<br>RRID: AB_823528 |
| Rabbit monoclonal anti-H3K27ac | Cell Signaling Technology | Cat # 8173<br>RRID: AB_10949503 |
| Rabbit polyclonal anti-H3K27ac (ChIP-Seq) | Abcam | Cat # 4729<br>RRID: AB_2118291 |
| Mouse monoclonal anti-Histone H3 | Cell Signaling Technology | Cat # 14269<br>RRID: AB_2756816 |
| Mouse monoclonal anti-H4K20ac | Active Motif | Cat # 61531<br>RRID: AB_2793672 |
| Rabbit polyclonal anti-H4Kpolyac | Thermo Fisher Scientific | Cat # PA1-84526<br>RRID: AB_2116718 |
| Rabbit polyclonal anti-H4 | Cell Signaling Technology | Cat # 2592<br>RRID: AB_2118614 |
| Mouse monoclonal anti-SDHA | Abcam | Cat # 14715<br>RRID: AB_301433 |
| Mouse monoclonal anti-SDHB | Abcam | Cat # 14714<br>RRID: AB_301432 |
| Rabbit monoclonal anti-SDHC | Abcam | Cat # 155999<br>RRID: AB_2810989 |
| Rabbit monoclonal anti-Brd4 (Immunoblot) | Abcam | Cat # 128874<br>RRID: AB_11145462 |
| Rabbit monoclonal anti-Brd4 (ChIP and ChIP-Seq) | Abcam | Cat # 243862<br>RRID: AB_3096484 |
| Rabbit Normal IgG control (ChIP) | Cell Signaling Technology | Cat # 2729<br>RRID: AB_1031062 |
| Rabbit polyclonal anti-P-PDHA1 (S232) | Millipore Sigma | Cat # AP1063<br>RRID: AB_10616070 |
| Rabbit polyclonal anti-P-PDHA1 (S293) | Abcam | Cat # 92696<br>RRID: AB_10711672 |
| Rabbit polyclonal anti-P-PDHA1 (S300) | Millipore Sigma | Cat # AP1064<br>RRID: AB_10618090 |
| Mouse monoclonal anti-PDHA1 | Abcam | Cat # 110330<br>RRID: AB_10858459 |
| Rabbit polyclonal anti-PDK4 | Proteintech | Cat # 12949-1-AP<br>RRID: AB_2161499 |
| Mouse monoclonal anti-β-Actin | Millipore Sigma | Cat # A5441<br>RRID: AB_476744 |
| Mouse monoclonal anti-α-Tubulin | Santa Cruz | Cat # 23948<br>RRID: AB_628410 |
| Rabbit monoclonal anti-GAPDH | Cell Signaling Technology | Cat # 5174<br>RRID: AB_10622025 |
| Mouse monoclonal anti-Vinculin | Santa Cruz | Cat # 73614<br>RRID: AB_2941767 |

**Supplementary Table 2.**
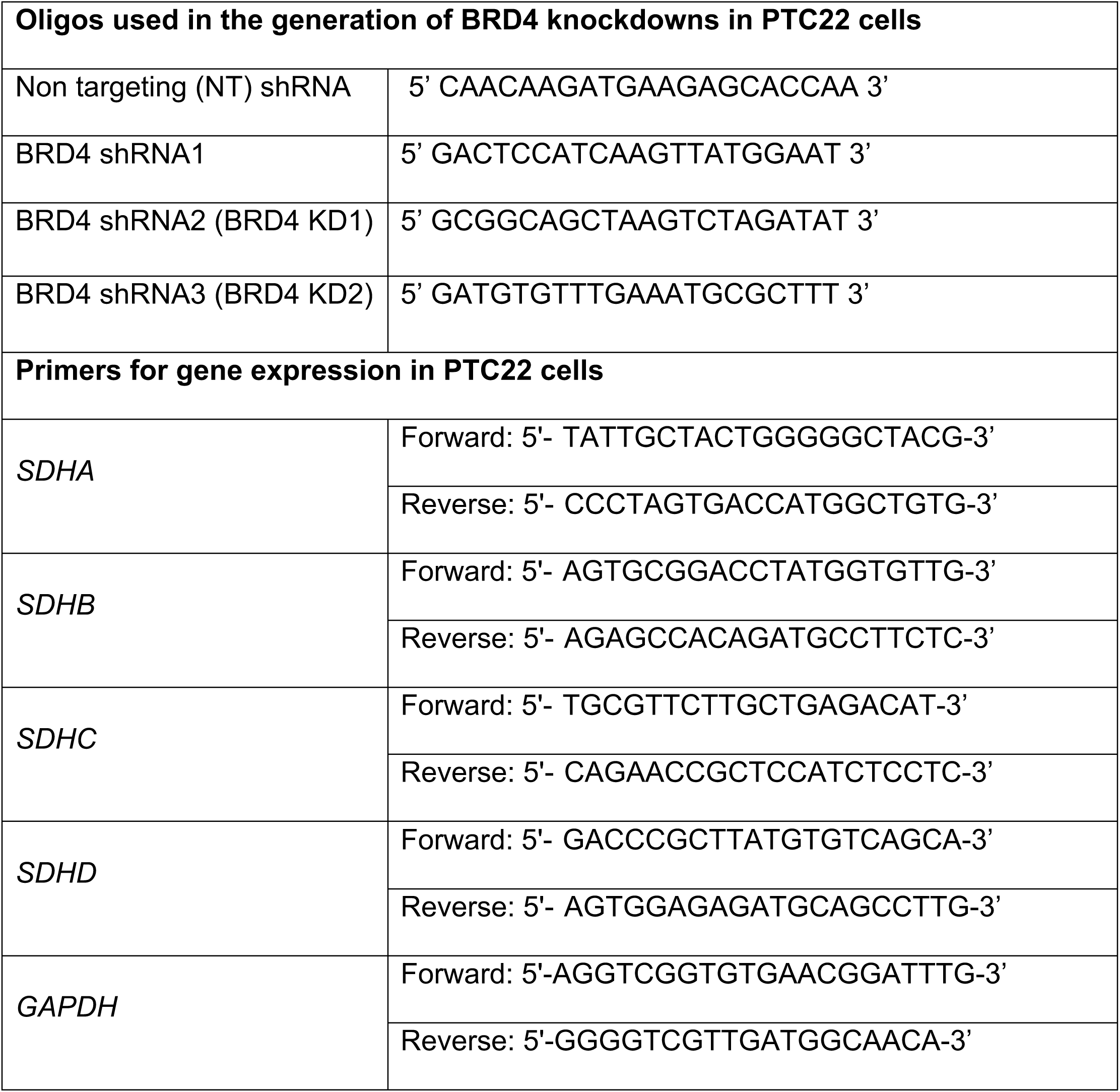
List of primers/oligos.

