## Supplementary figures and images for "A Bromodomain and Extra-Terminal motif protein-dependent epigenetic–mitochondrial axis mediates cadmium cytotoxicity"

### Supplementary Figures

#### Figure S1

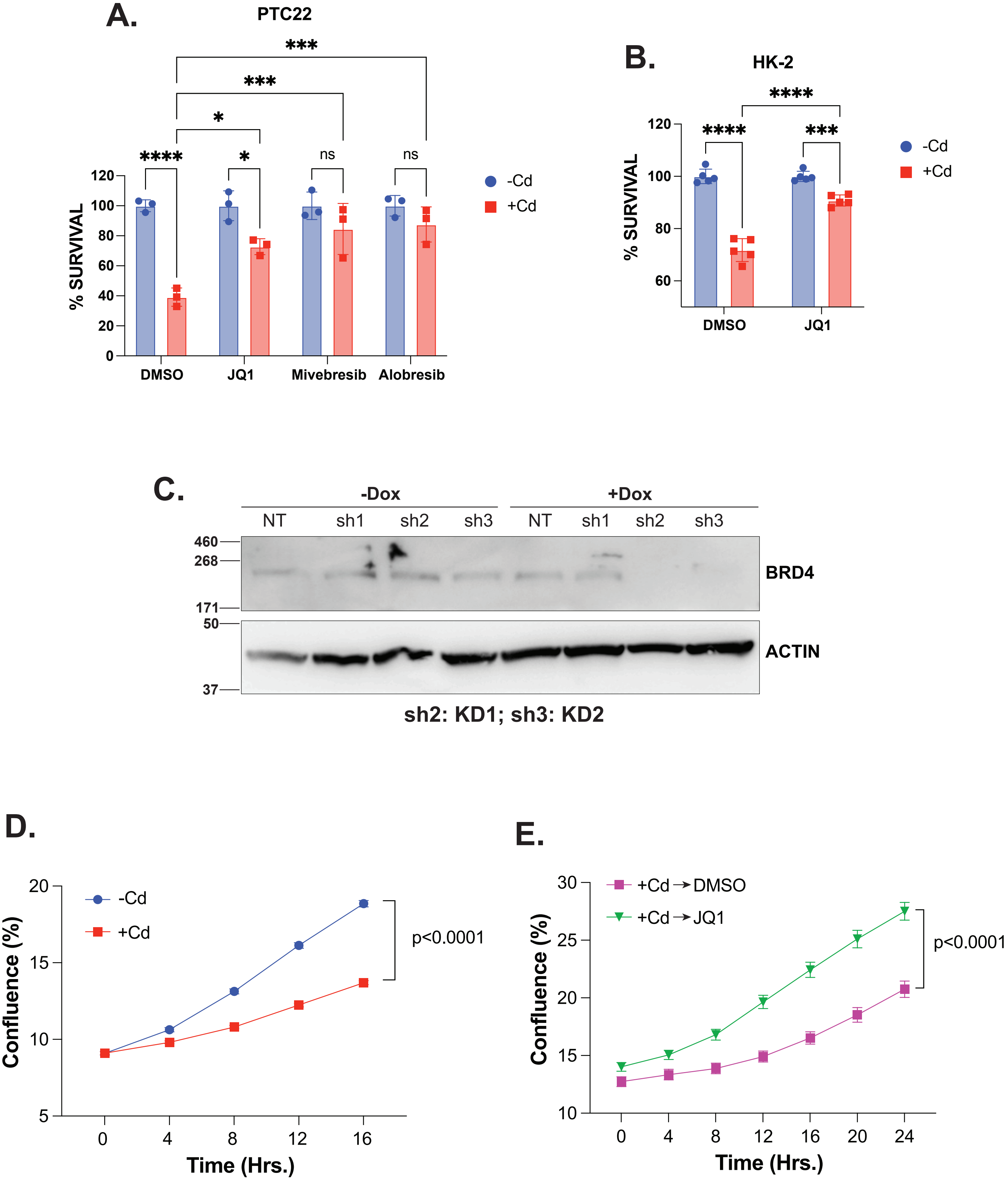

A.
PTC22
***
***
*
****
*
ns
ns
% SURVIVAL
120
100
80
60
40
20
0
DMSO
JQ1
Mivebresib
Alobresib
-Cd
+Cd
B.
HK-2
****
****
***
% SURVIVAL
120
100
80
60
DMSO
JQ1
-Cd
+Cd
C.
-Dox
+Dox
NT sh1 sh2 sh3 NT sh1 sh2 sh3
460
268
171
BRD4
50
37
ACTIN
sh2: KD1; sh3: KD2
D.
Confluence (%)
20
15
10
5
-Cd
+Cd
p<0.0001
0 4 8 12 16
Time (Hrs.)
E.
Confluence (%)
30
25
20
15
10
+Cd → DMSO
+Cd → JQ1
p<0.0001
0 4 8 12 16 20 24
Time (Hrs.)

Figure S2

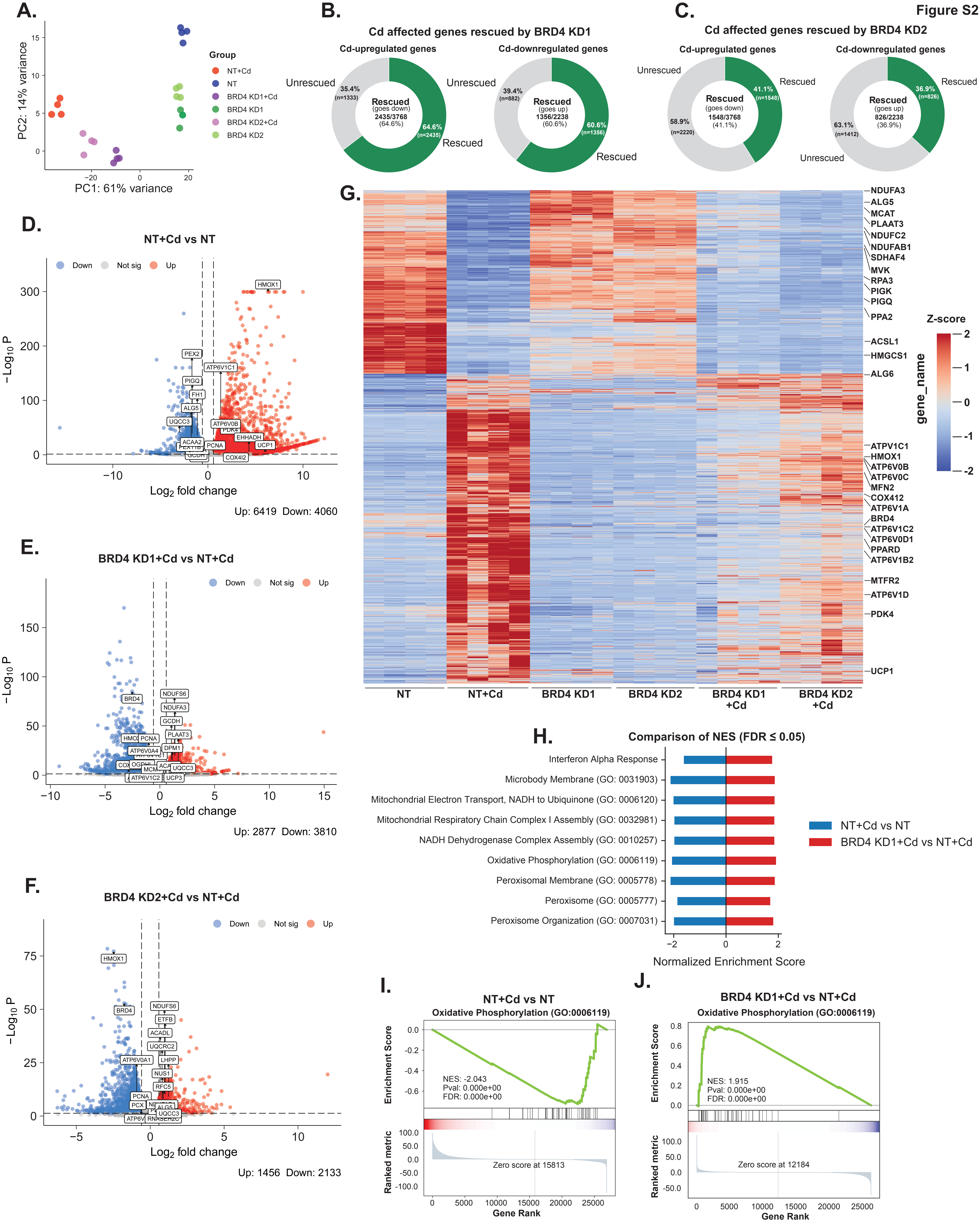

A.
PC2: 14% variance
15
10
5
0
−20
0
20
PC1: 61% variance
Group
NT+Cd
NT
BRD4 KD1+Cd
BRD4 KD1
BRD4 KD2+Cd
BRD4 KD2
B.
Cd affected genes rescued by BRD4 KD1
Cd-upregulated genes
Unrescued
35.4% (n=1333)
Rescued (goes down) 2435/3768 (64.6%)
64.6% (n=2435)
Rescued
Cd-downregulated genes
Unrescued
39.4% (n=882)
Rescued (goes up) 1356/2238 (60.6%)
60.6% (n=1356)
Rescued
C.
Cd affected genes rescued by BRD4 KD2
Cd-upregulated genes
Unrescued
58.9% (n=2220)
Rescued (goes down) 1548/3768 (41.1%)
41.1% (n=1548)
Rescued
Cd-downregulated genes
Unrescued
63.1% (n=1412)
Rescued (goes up) 826/2238 (36.9%)
36.9% (n=826)
Rescued
D.
NT+Cd vs NT
Down
Not sig
Up
$-Log_{10}$ P
300
200
100
0
HMOX1
PEX2
ATP6V1C1
PIGQ
FH1
ALG5
UQCC3
ATP6V0B
PDK4
EHHADH
ACAA2
PEX11B
PCNA
UCP1
GCDH
COX4I2
−10
0
10
$Log_2$ fold change
Up: 6419 Down: 4060
E.
BRD4 KD1+Cd vs NT+Cd
Down
Not sig
Up
$-Log_{10}$ P
150
100
50
0
BRD4
NDUFS6
NDUFA3
GCDH
PLAAT3
HMOX
PCNA
DPM1
ATP6V0A4
ATP6V1C1
COX
OGDHL
MCM
ACA
UQCC3
ATP6V1C2
UCP3
−10
−5
0
5
10
15
$Log_2$ fold change
Up: 2877 Down: 3810
F.
BRD4 KD2+Cd vs NT+Cd
Down
Not sig
Up
$-Log_{10}$ P
75
50
25
0
HMOX1
BRD4
NDUFS6
ETFB
ACADL
UQCRC2
ATP6V0A1
LHPP
NUS1
RFC5
PCNA
PCX
NDUFAB1
ALG5
UQCC3
ATP6V
RNASEH2C
−5
0
5
10
$Log_2$ fold change
Up: 1456 Down: 2133
G.
NDUFA3
ALG5
MCAT
PLAAT3
NDUFC2
NDUFAB1
SDHAF4
MVK
RPA3
PIGK
PIGQ
PPA2
ACSL1
HMGCS1
ALG6
ATPV1C1
HMOX1
ATP6V0B
ATP6V0C
MFN2
COX412
ATP6V1A
BRD4
ATP6V1C2
ATP6V0D1
PPARD
ATP6V1B2
MTFR2
ATP6V1D
PDK4
UCP1
NT
NT+Cd
BRD4 KD1
BRD4 KD2
BRD4 KD1 +Cd
BRD4 KD2 +Cd
gene_name
Z-score
2
1
0
-1
-2
H.
Comparison of NES (FDR ≤ 0.05)
Interferon Alpha Response
Microbody Membrane (GO: 0031903)
Mitochondrial Electron Transport, NADH to Ubiquinone (GO: 0006120)
Mitochondrial Respiratory Chain Complex I Assembly (GO: 0032981)
NADH Dehydrogenase Complex Assembly (GO: 0010257)
Oxidative Phosphorylation (GO: 0006119)
Peroxisomal Membrane (GO: 0005778)
Peroxisome (GO: 0005777)
Peroxisome Organization (GO: 0007031)
−2
0
2
Normalized Enrichment Score
NT+Cd vs NT
BRD4 KD1+Cd vs NT+Cd
I.
NT+Cd vs NT
Oxidative Phosphorylation (GO:0006119)
Enrichment Score
0.0
-0.2
-0.4
-0.6
NES: -2.043
Pval: 0.000e+00
FDR: 0.000e+00
Ranked metric
100.0
50.0
0.0
-50.0
-100.0
Zero score at 15813
0
5000
10000
15000
20000
25000
Gene Rank
J.
BRD4 KD1+Cd vs NT+Cd
Oxidative Phosphorylation (GO:0006119)
Enrichment Score
0.8
0.6
0.4
0.2
0.0
NES: 1.915
Pval: 0.000e+00
FDR: 0.000e+00
Ranked metric
100.0
50.0
0.0
-50.0
Zero score at 12184
0
5000
10000
15000
20000
25000
Gene Rank

#### Figure S3

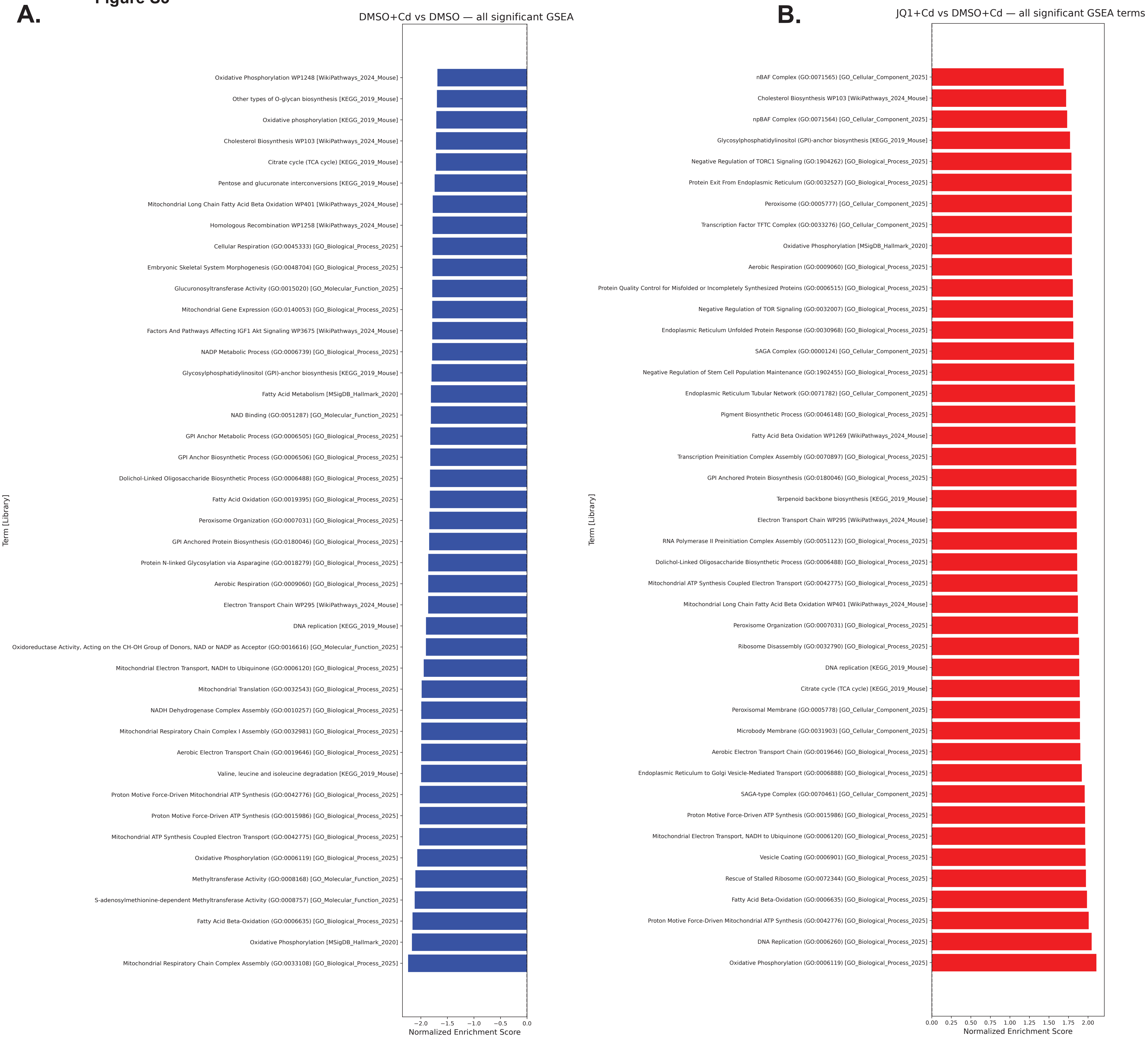


A.
DMSO+Cd vs DMSO — all significant GSEA
Term [Library]
Oxidative Phosphorylation WP1248 [WikiPathways_2024_Mouse]
Other types of O-glycan biosynthesis [KEGG_2019_Mouse]
Oxidative phosphorylation [KEGG_2019_Mouse]
Cholesterol Biosynthesis WP103 [WikiPathways_2024_Mouse]
Citrate cycle (TCA cycle) [KEGG_2019_Mouse]
Pentose and glucuronate interconversions [KEGG_2019_Mouse]
Mitochondrial Long Chain Fatty Acid Beta Oxidation WP401 [WikiPathways_2024_Mouse]
Homologous Recombination WP1258 [WikiPathways_2024_Mouse]
Cellular Respiration (GO:0045333) [GO_Biological_Process_2025]
Embryonic Skeletal System Morphogenesis (GO:0048704) [GO_Biological_Process_2025]
Glucuronosyltransferase Activity (GO:0015020) [GO_Molecular_Function_2025]
Mitochondrial Gene Expression (GO:0140053) [GO_Biological_Process_2025]
Factors And Pathways Affecting IGF1 Akt Signaling WP3675 [WikiPathways_2024_Mouse]
NADP Metabolic Process (GO:0006739) [GO_Biological_Process_2025]
Glycosylphosphatidylinositol (GPI)-anchor biosynthesis [KEGG_2019_Mouse]
Fatty Acid Metabolism [MSigDB_Hallmark_2020]
NAD Binding (GO:0051287) [GO_Molecular_Function_2025]
GPI Anchor Metabolic Process (GO:0006505) [GO_Biological_Process_2025]
GPI Anchor Biosynthetic Process (GO:0006506) [GO_Biological_Process_2025]
Dolichol-Linked Oligosaccharide Biosynthetic Process (GO:0006488) [GO_Biological_Process_2025]
Fatty Acid Oxidation (GO:0019395) [GO_Biological_Process_2025]
Peroxisome Organization (GO:0007031) [GO_Biological_Process_2025]
GPI Anchored Protein Biosynthesis (GO:0180046) [GO_Biological_Process_2025]
Protein N-linked Glycosylation via Asparagine (GO:0018279) [GO_Biological_Process_2025]
Aerobic Respiration (GO:0009060) [GO_Biological_Process_2025]
Electron Transport Chain WP295 [WikiPathways_2024_Mouse]
DNA replication [KEGG_2019_Mouse]
Oxidoreductase Activity, Acting on the CH-OH Group of Donors, NAD or NADP as Acceptor (GO:0016616) [GO_Molecular_Function_2025]
Mitochondrial Electron Transport, NADH to Ubiquinone (GO:0006120) [GO_Biological_Process_2025]
Mitochondrial Translation (GO:0032543) [GO_Biological_Process_2025]
NADH Dehydrogenase Complex Assembly (GO:0010257) [GO_Biological_Process_2025]
Mitochondrial Respiratory Chain Complex I Assembly (GO:0032981) [GO_Biological_Process_2025]
Aerobic Electron Transport Chain (GO:0019646) [GO_Biological_Process_2025]
Valine, leucine and isoleucine degradation [KEGG_2019_Mouse]
Proton Motive Force-Driven Mitochondrial ATP Synthesis (GO:0042776) [GO_Biological_Process_2025]
Proton Motive Force-Driven ATP Synthesis (GO:0015986) [GO_Biological_Process_2025]
Mitochondrial ATP Synthesis Coupled Electron Transport (GO:0042775) [GO_Biological_Process_2025]
Oxidative Phosphorylation (GO:0006119) [GO_Biological_Process_2025]
Methyltransferase Activity (GO:0008168) [GO_Molecular_Function_2025]
S-adenosylmethionine-dependent Methyltransferase Activity (GO:0008757) [GO_Molecular_Function_2025]
Fatty Acid Beta-Oxidation (GO:0006635) [GO_Biological_Process_2025]
Oxidative Phosphorylation [MSigDB_Hallmark_2020]
Mitochondrial Respiratory Chain Complex Assembly (GO:0033108) [GO_Biological_Process_2025]
−2.0 −1.5 −1.0 −0.5 0.0
Normalized Enrichment Score
B.
JQ1+Cd vs DMSO+Cd — all significant GSEA terms
Term [Library]
nBAF Complex (GO:0071565) [GO_Cellular_Component_2025]
Cholesterol Biosynthesis WP103 [WikiPathways_2024_Mouse]
npBAF Complex (GO:0071564) [GO_Cellular_Component_2025]
Glycosylphosphatidylinositol (GPI)-anchor biosynthesis [KEGG_2019_Mouse]
Negative Regulation of TORC1 Signaling (GO:1904262) [GO_Biological_Process_2025]
Protein Exit From Endoplasmic Reticulum (GO:0032527) [GO_Biological_Process_2025]
Peroxisome (GO:0005777) [GO_Cellular_Component_2025]
Transcription Factor TFTC Complex (GO:0033276) [GO_Cellular_Component_2025]
Oxidative Phosphorylation [MSigDB_Hallmark_2020]
Aerobic Respiration (GO:0009060) [GO_Biological_Process_2025]
Protein Quality Control for Misfolded or Incompletely Synthesized Proteins (GO:0006515) [GO_Biological_Process_2025]
Negative Regulation of TOR Signaling (GO:0032007) [GO_Biological_Process_2025]
Endoplasmic Reticulum Unfolded Protein Response (GO:0030968) [GO_Biological_Process_2025]
SAGA Complex (GO:0000124) [GO_Cellular_Component_2025]
Negative Regulation of Stem Cell Population Maintenance (GO:1902455) [GO_Biological_Process_2025]
Endoplasmic Reticulum Tubular Network (GO:0071782) [GO_Cellular_Component_2025]
Pigment Biosynthetic Process (GO:0046148) [GO_Biological_Process_2025]
Fatty Acid Beta Oxidation WP1269 [WikiPathways_2024_Mouse]
Transcription Preinitiation Complex Assembly (GO:0070897) [GO_Biological_Process_2025]
GPI Anchored Protein Biosynthesis (GO:0180046) [GO_Biological_Process_2025]
Terpenoid backbone biosynthesis [KEGG_2019_Mouse]
Electron Transport Chain WP295 [WikiPathways_2024_Mouse]
RNA Polymerase II Preinitiation Complex Assembly (GO:0051123) [GO_Biological_Process_2025]
Dolichol-Linked Oligosaccharide Biosynthetic Process (GO:0006488) [GO_Biological_Process_2025]
Mitochondrial ATP Synthesis Coupled Electron Transport (GO:0042775) [GO_Biological_Process_2025]
Mitochondrial Long Chain Fatty Acid Beta Oxidation WP401 [WikiPathways_2024_Mouse]
Peroxisome Organization (GO:0007031) [GO_Biological_Process_2025]
Ribosome Disassembly (GO:0032790) [GO_Biological_Process_2025]
DNA replication [KEGG_2019_Mouse]
Citrate cycle (TCA cycle) [KEGG_2019_Mouse]
Peroxisomal Membrane (GO:0005778) [GO_Cellular_Component_2025]
Microbody Membrane (GO:0031903) [GO_Cellular_Component_2025]
Aerobic Electron Transport Chain (GO:0019646) [GO_Biological_Process_2025]
Endoplasmic Reticulum to Golgi Vesicle-Mediated Transport (GO:0006888) [GO_Biological_Process_2025]
SAGA-type Complex (GO:0070461) [GO_Cellular_Component_2025]
Proton Motive Force-Driven ATP Synthesis (GO:0015986) [GO_Biological_Process_2025]
Mitochondrial Electron Transport, NADH to Ubiquinone (GO:0006120) [GO_Biological_Process_2025]
Vesicle Coating (GO:0006901) [GO_Biological_Process_2025]
Rescue of Stalled Ribosome (GO:0072344) [GO_Biological_Process_2025]
Fatty Acid Beta-Oxidation (GO:0006635) [GO_Biological_Process_2025]
Proton Motive Force-Driven Mitochondrial ATP Synthesis (GO:0042776) [GO_Biological_Process_2025]
DNA Replication (GO:0006260) [GO_Biological_Process_2025]
Oxidative Phosphorylation (GO:0006119) [GO_Biological_Process_2025]
0.00 0.25 0.50 0.75 1.00 1.25 1.50 1.75 2.00
Normalized Enrichment Score

#### Figure S4

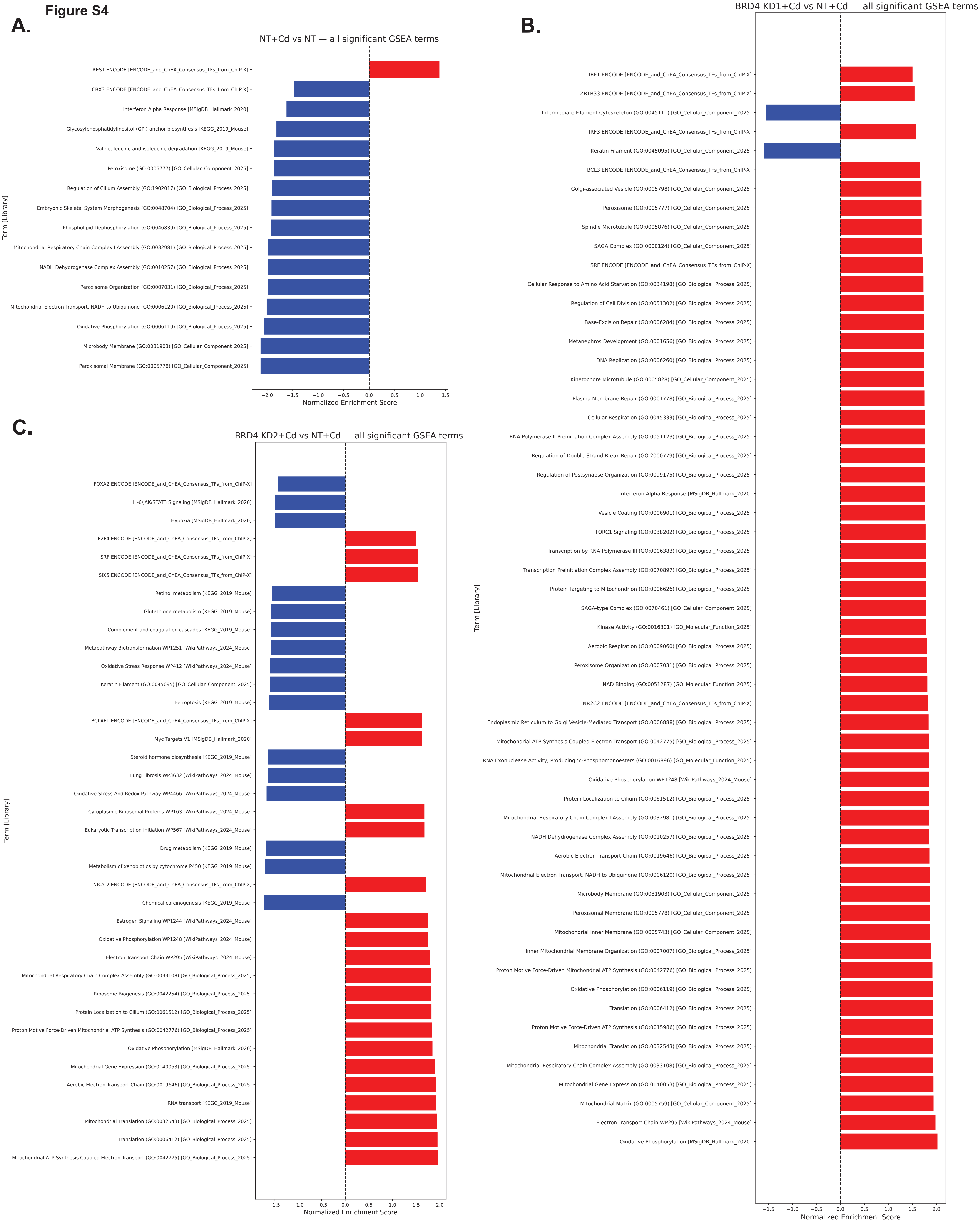


A.
NT+Cd vs NT — all significant GSEA terms
Term [Library]
REST ENCODE [ENCODE_and_ChEA_Consensus_TFs_from_ChIP-X]
CBX3 ENCODE [ENCODE_and_ChEA_Consensus_TFs_from_ChIP-X]
Interferon Alpha Response [MSigDB_Hallmark_2020]
Glycosylphosphatidylinositol (GPI)-anchor biosynthesis [KEGG_2019_Mouse]
Valine, leucine and isoleucine degradation [KEGG_2019_Mouse]
Peroxisome (GO:0005777) [GO_Cellular_Component_2025]
Regulation of Cilium Assembly (GO:1902017) [GO_Biological_Process_2025]
Embryonic Skeletal System Morphogenesis (GO:0048704) [GO_Biological_Process_2025]
Phospholipid Dephosphorylation (GO:0046839) [GO_Biological_Process_2025]
Mitochondrial Respiratory Chain Complex I Assembly (GO:0032981) [GO_Biological_Process_2025]
NADH Dehydrogenase Complex Assembly (GO:0010257) [GO_Biological_Process_2025]
Peroxisome Organization (GO:0007031) [GO_Biological_Process_2025]
Mitochondrial Electron Transport, NADH to Ubiquinone (GO:0006120) [GO_Biological_Process_2025]
Oxidative Phosphorylation (GO:0006119) [GO_Biological_Process_2025]
Microbody Membrane (GO:0031903) [GO_Cellular_Component_2025]
Peroxisomal Membrane (GO:0005778) [GO_Cellular_Component_2025]
−2.0 −1.5 −1.0 −0.5 0.0 0.5 1.0 1.5
Normalized Enrichment Score
B.
BRD4 KD1+Cd vs NT+Cd — all significant GSEA terms
Term [Library]
IRF1 ENCODE [ENCODE_and_ChEA_Consensus_TFs_from_ChIP-X]
ZBTB33 ENCODE [ENCODE_and_ChEA_Consensus_TFs_from_ChIP-X]
Intermediate Filament Cytoskeleton (GO:0045111) [GO_Cellular_Component_2025]
IRF3 ENCODE [ENCODE_and_ChEA_Consensus_TFs_from_ChIP-X]
Keratin Filament (GO:0045095) [GO_Cellular_Component_2025]
BCL3 ENCODE [ENCODE_and_ChEA_Consensus_TFs_from_ChIP-X]
Golgi-associated Vesicle (GO:0005798) [GO_Cellular_Component_2025]
Peroxisome (GO:0005777) [GO_Cellular_Component_2025]
Spindle Microtubule (GO:0005876) [GO_Cellular_Component_2025]
SAGA Complex (GO:0000124) [GO_Cellular_Component_2025]
SRF ENCODE [ENCODE_and_ChEA_Consensus_TFs_from_ChIP-X]
Cellular Response to Amino Acid Starvation (GO:0034198) [GO_Biological_Process_2025]
Regulation of Cell Division (GO:0051302) [GO_Biological_Process_2025]
Base-Excision Repair (GO:0006284) [GO_Biological_Process_2025]
Metanephros Development (GO:0001656) [GO_Biological_Process_2025]
DNA Replication (GO:0006260) [GO_Biological_Process_2025]
Kinetochore Microtubule (GO:0005828) [GO_Cellular_Component_2025]
Plasma Membrane Repair (GO:0001778) [GO_Biological_Process_2025]
Cellular Respiration (GO:0045333) [GO_Biological_Process_2025]
RNA Polymerase II Preinitiation Complex Assembly (GO:0051123) [GO_Biological_Process_2025]
Regulation of Double-Strand Break Repair (GO:2000779) [GO_Biological_Process_2025]
Regulation of Postsynapse Organization (GO:0099175) [GO_Biological_Process_2025]
Interferon Alpha Response [MSigDB_Hallmark_2020]
Vesicle Coating (GO:0006901) [GO_Biological_Process_2025]
TORC1 Signaling (GO:0038202) [GO_Biological_Process_2025]
Transcription by RNA Polymerase III (GO:0006383) [GO_Biological_Process_2025]
Transcription Preinitiation Complex Assembly (GO:0070897) [GO_Biological_Process_2025]
Protein Targeting to Mitochondrion (GO:0006626) [GO_Biological_Process_2025]
SAGA-type Complex (GO:0070461) [GO_Cellular_Component_2025]
Kinase Activity (GO:0016301) [GO_Molecular_Function_2025]
Aerobic Respiration (GO:0009060) [GO_Biological_Process_2025]
Peroxisome Organization (GO:0007031) [GO_Biological_Process_2025]
NAD Binding (GO:0051287) [GO_Molecular_Function_2025]
NR2C2 ENCODE [ENCODE_and_ChEA_Consensus_TFs_from_ChIP-X]
Endoplasmic Reticulum to Golgi Vesicle-Mediated Transport (GO:0006888) [GO_Biological_Process_2025]
Mitochondrial ATP Synthesis Coupled Electron Transport (GO:0042775) [GO_Biological_Process_2025]
RNA Exonuclease Activity, Producing 5'-Phosphomonoesters (GO:0016896) [GO_Molecular_Function_2025]
Oxidative Phosphorylation WP1248 [WikiPathways_2024_Mouse]
Protein Localization to Cilium (GO:0061512) [GO_Biological_Process_2025]
Mitochondrial Respiratory Chain Complex I Assembly (GO:0032981) [GO_Biological_Process_2025]
NADH Dehydrogenase Complex Assembly (GO:0010257) [GO_Biological_Process_2025]
Aerobic Electron Transport Chain (GO:0019646) [GO_Biological_Process_2025]
Mitochondrial Electron Transport, NADH to Ubiquinone (GO:0006120) [GO_Biological_Process_2025]
Microbody Membrane (GO:0031903) [GO_Cellular_Component_2025]
Peroxisomal Membrane (GO:0005778) [GO_Cellular_Component_2025]
Mitochondrial Inner Membrane (GO:0005743) [GO_Cellular_Component_2025]
Inner Mitochondrial Membrane Organization (GO:0007007) [GO_Biological_Process_2025]
Proton Motive Force-Driven Mitochondrial ATP Synthesis (GO:0042776) [GO_Biological_Process_2025]
Oxidative Phosphorylation (GO:0006119) [GO_Biological_Process_2025]
Translation (GO:0006412) [GO_Biological_Process_2025]
Proton Motive Force-Driven ATP Synthesis (GO:0015986) [GO_Biological_Process_2025]
Mitochondrial Translation (GO:0032543) [GO_Biological_Process_2025]
Mitochondrial Respiratory Chain Complex Assembly (GO:0033108) [GO_Biological_Process_2025]
Mitochondrial Gene Expression (GO:0140053) [GO_Biological_Process_2025]
Mitochondrial Matrix (GO:0005759) [GO_Cellular_Component_2025]
Electron Transport Chain WP295 [WikiPathways_2024_Mouse]
Oxidative Phosphorylation [MSigDB_Hallmark_2020]
−1.5 −1.0 −0.5 0.0 0.5 1.0 1.5 2.0
Normalized Enrichment Score
C.
BRD4 KD2+Cd vs NT+Cd — all significant GSEA terms
Term [Library]
FOXA2 ENCODE [ENCODE_and_ChEA_Consensus_TFs_from_ChIP-X]
IL-6/JAK/STAT3 Signaling [MSigDB_Hallmark_2020]
Hypoxia [MSigDB_Hallmark_2020]
E2F4 ENCODE [ENCODE_and_ChEA_Consensus_TFs_from_ChIP-X]
SRF ENCODE [ENCODE_and_ChEA_Consensus_TFs_from_ChIP-X]
SIX5 ENCODE [ENCODE_and_ChEA_Consensus_TFs_from_ChIP-X]
Retinol metabolism [KEGG_2019_Mouse]
Glutathione metabolism [KEGG_2019_Mouse]
Complement and coagulation cascades [KEGG_2019_Mouse]
Metapathway Biotransformation WP1251 [WikiPathways_2024_Mouse]
Oxidative Stress Response WP412 [WikiPathways_2024_Mouse]
Keratin Filament (GO:0045095) [GO_Cellular_Component_2025]
Ferroptosis [KEGG_2019_Mouse]
BCLAF1 ENCODE [ENCODE_and_ChEA_Consensus_TFs_from_ChIP-X]
Myc Targets V1 [MSigDB_Hallmark_2020]
Steroid hormone biosynthesis [KEGG_2019_Mouse]
Lung Fibrosis WP3632 [WikiPathways_2024_Mouse]
Oxidative Stress And Redox Pathway WP4466 [WikiPathways_2024_Mouse]
Cytoplasmic Ribosomal Proteins WP163 [WikiPathways_2024_Mouse]
Eukaryotic Transcription Initiation WP567 [WikiPathways_2024_Mouse]
Drug metabolism [KEGG_2019_Mouse]
Metabolism of xenobiotics by cytochrome P450 [KEGG_2019_Mouse]
NR2C2 ENCODE [ENCODE_and_ChEA_Consensus_TFs_from_ChIP-X]
Chemical carcinogenesis [KEGG_2019_Mouse]
Estrogen Signaling WP1244 [WikiPathways_2024_Mouse]
Oxidative Phosphorylation WP1248 [WikiPathways_2024_Mouse]
Electron Transport Chain WP295 [WikiPathways_2024_Mouse]
Mitochondrial Respiratory Chain Complex Assembly (GO:0033108) [GO_Biological_Process_2025]
Ribosome Biogenesis (GO:0042254) [GO_Biological_Process_2025]
Protein Localization to Cilium (GO:0061512) [GO_Biological_Process_2025]
Proton Motive Force-Driven Mitochondrial ATP Synthesis (GO:0042776) [GO_Biological_Process_2025]
Oxidative Phosphorylation [MSigDB_Hallmark_2020]
Mitochondrial Gene Expression (GO:0140053) [GO_Biological_Process_2025]
Aerobic Electron Transport Chain (GO:0019646) [GO_Biological_Process_2025]
RNA transport [KEGG_2019_Mouse]
Mitochondrial Translation (GO:0032543) [GO_Biological_Process_2025]
Translation (GO:0006412) [GO_Biological_Process_2025]
Mitochondrial ATP Synthesis Coupled Electron Transport (GO:0042775) [GO_Biological_Process_2025]
−1.5 −1.0 −0.5 0.0 0.5 1.0 1.5 2.0
Normalized Enrichment Score

#### Figure S5

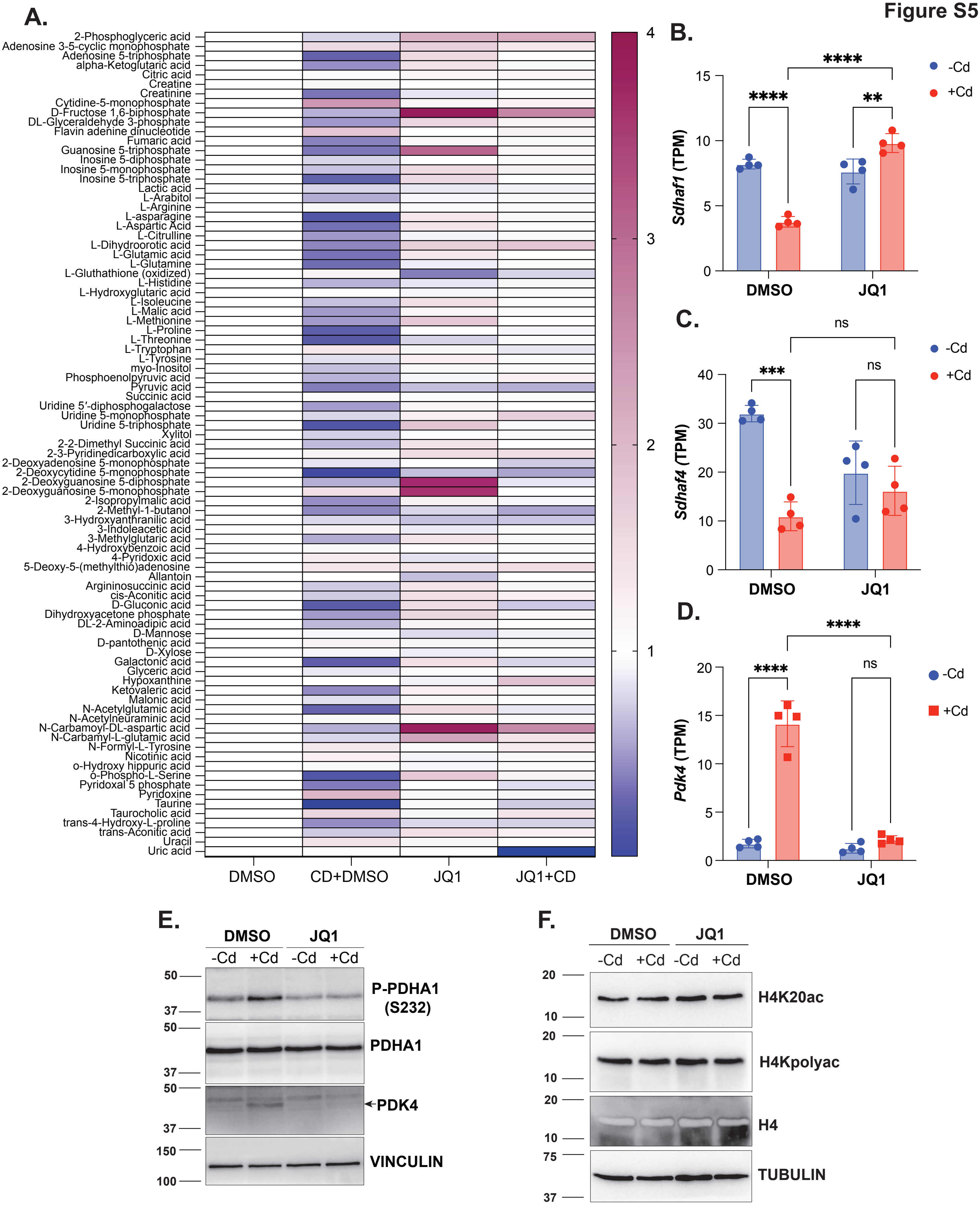

A.
2-Phosphoglyceric acid
Adenosine 3-5-cyclic monophosphate
Adenosine 5-triphosphate
alpha-Ketoglutaric acid
Citric acid
Creatine
Creatinine
Cytidine-5-monophosphate
D-Fructose 1,6-biphosphate
DL-Glyceraldehyde 3-phosphate
Flavin adenine dinucleotide
Fumaric acid
Guanosine 5-triphosphate
Inosine 5-diphosphate
Inosine 5-monophosphate
Inosine 5-triphosphate
Lactic acid
L-Arabitol
L-Arginine
L-asparagine
L-Aspartic Acid
L-Citrulline
L-Dihydroorotic acid
L-Glutamic acid
L-Glutamine
L-Gluthathione (oxidized)
L-Histidine
L-Hydroxyglutaric acid
L-Isoleucine
L-Malic acid
L-Methionine
L-Proline
L-Threonine
L-Tryptophan
L-Tyrosine
myo-Inositol
Phosphoenolpyruvic acid
Pyruvic acid
Succinic acid
Uridine 5′-diphosphogalactose
Uridine 5-monophosphate
Uridine 5-triphosphate
Xylitol
2-2-Dimethyl Succinic acid
2-3-Pyridinedicarboxylic acid
2-Deoxyadenosine 5-monophosphate
2-Deoxycytidine 5-monophosphate
2-Deoxyguanosine 5-diphosphate
2-Deoxyguanosine 5-monophosphate
2-Isopropylmalic acid
2-Methyl-1-butanol
3-Hydroxyanthranilic acid
3-Indoleacetic acid
3-Methylglutaric acid
4-Hydroxybenzoic acid
4-Pyridoxic acid
5-Deoxy-5-(methylthio)adenosine
Allantoin
Argininosuccinic acid
cis-Aconitic acid
D-Gluconic acid
Dihydroxyacetone phosphate
DL-2-Aminoadipic acid
D-Mannose
D-pantothenic acid
D-Xylose
Galactonic acid
Glyceric acid
Hypoxanthine
Ketovaleric acid
Malonic acid
N-Acetylglutamic acid
N-Acetylneuraminic acid
N-Carbamoyl-DL-aspartic acid
N-Carbamyl-L-glutamic acid
N-Formyl-L-Tyrosine
Nicotinic acid
o-Hydroxy hippuric acid
o-Phospho-L-Serine
Pyridoxal 5 phosphate
Pyridoxine
Taurine
Taurocholic acid
trans-4-Hydroxy-L-proline
trans-Aconitic acid
Uracil
Uric acid
DMSO
CD+DMSO
JQ1
JQ1+CD
4
3
2
1
B.
Sdhaf1 (TPM)
15
10
5
0
****
****
**
DMSO
JQ1
-Cd
+Cd
C.
Sdhaf4 (TPM)
40
30
20
10
0
***
ns
ns
DMSO
JQ1
-Cd
+Cd
D.
Pdk4 (TPM)
20
15
10
5
0
****
****
ns
DMSO
JQ1
-Cd
+Cd
E.
DMSO
JQ1
-Cd
+Cd
-Cd
+Cd
50
37
P-PDHA1 (S232)
50
37
PDHA1
50
37
PDK4
150
100
VINCULIN
F.
DMSO
JQ1
-Cd
+Cd
-Cd
+Cd
20
10
H4K20ac
20
10
H4Kpolyac
20
10
H4
75
37
TUBULIN

#### Figure S6

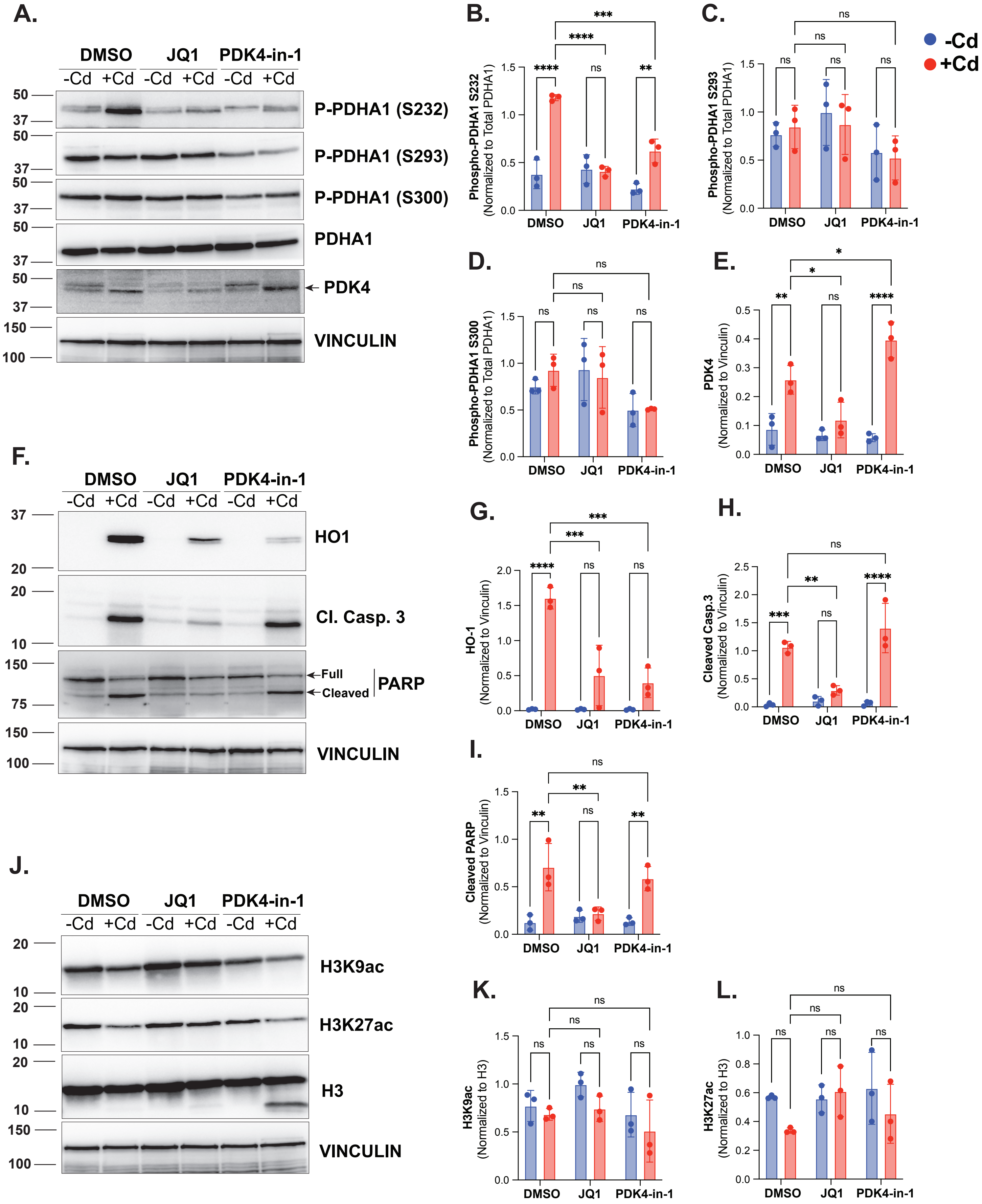


-Cd
+Cd

A.
DMSO JQ1 PDK4-in-1
-Cd +Cd -Cd +Cd -Cd +Cd
50
37
P-PDHA1 (S232)
50
37
P-PDHA1 (S293)
50
37
P-PDHA1 (S300)
50
37
PDHA1
50
37
PDK4
150
100
VINCULIN

B.
Phospho-PDHA1 S232
(Normalized to Total PDHA1)
0.0 0.5 1.0 1.5
*** 
**** 
**** ns **
DMSO JQ1 PDK4-in-1

C.
Phospho-PDHA1 S293
(Normalized to Total PDHA1)
0.0 0.5 1.0 1.5
ns
ns
ns ns ns
DMSO JQ1 PDK4-in-1

D.
Phospho-PDHA1 S300
(Normalized to Total PDHA1)
0.0 0.5 1.0 1.5
ns
ns
ns ns ns
DMSO JQ1 PDK4-in-1

E.
PDK4
(Normalized to Vinculin)
0.0 0.1 0.2 0.3 0.4 0.5
*
*
** ns ****
DMSO JQ1 PDK4-in-1

F.
DMSO JQ1 PDK4-in-1
-Cd +Cd -Cd +Cd -Cd +Cd
37
20
HO1
20
10
Cl. Casp. 3
150
75
Full
Cleaved
PARP
150
100
VINCULIN

G.
HO-1
(Normalized to Vinculin)
0.0 0.5 1.0 1.5 2.0
***
***
**** ns ns
DMSO JQ1 PDK4-in-1

H.
Cleaved Casp.3
(Normalized to Vinculin)
0.0 0.5 1.0 1.5 2.0 2.5
ns
**
*** ns ****
DMSO JQ1 PDK4-in-1

I.
Cleaved PARP
(Normalized to Vinculin)
0.0 0.5 1.0 1.5
ns
**
** ns **
DMSO JQ1 PDK4-in-1

J.
DMSO JQ1 PDK4-in-1
-Cd +Cd -Cd +Cd -Cd +Cd
20
10
H3K9ac
20
10
H3K27ac
20
10
H3
150
100
VINCULIN

K.
H3K9ac
(Normalized to H3)
0.0 0.5 1.0 1.5
ns
ns
ns ns ns
DMSO JQ1 PDK4-in-1

L.
H3K27ac
(Normalized to H3)
0.0 0.2 0.4 0.6 0.8 1.0
ns
ns
ns ns ns
DMSO JQ1 PDK4-in-1

#### Figure S7

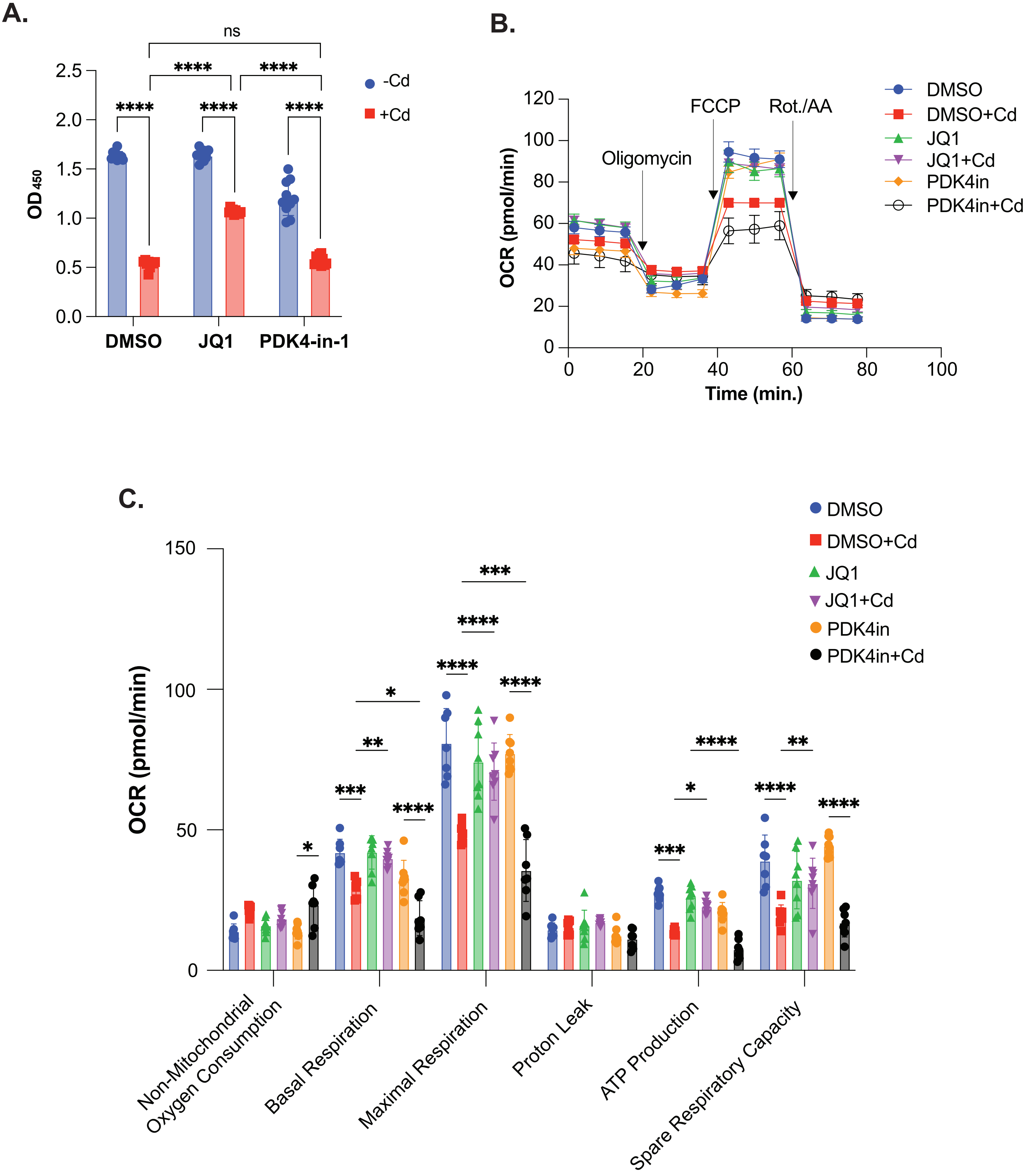

A.
ns
****
****
****
****
****
OD450
2.5
2.0
1.5
1.0
0.5
0.0
DMSO
JQ1
PDK4-in-1
-Cd
+Cd
B.
OCR (pmol/min)
120
100
80
60
40
20
0
0
20
40
60
80
100
Time (min.)
Oligomycin
FCCP
Rot./AA
DMSO
DMSO+Cd
JQ1
JQ1+Cd
PDK4in
PDK4in+Cd
C.
OCR (pmol/min)
150
100
50
0
*
***
**
*
****
****
****
***
****
***
*
****
****
**
****
Non-Mitochondrial Oxygen Consumption
Basal Respiration
Maximal Respiration
Proton Leak
ATP Production
Spare Respiratory Capacity
DMSO
DMSO+Cd
JQ1
JQ1+Cd
PDK4in
PDK4in+Cd

#### Figure S8

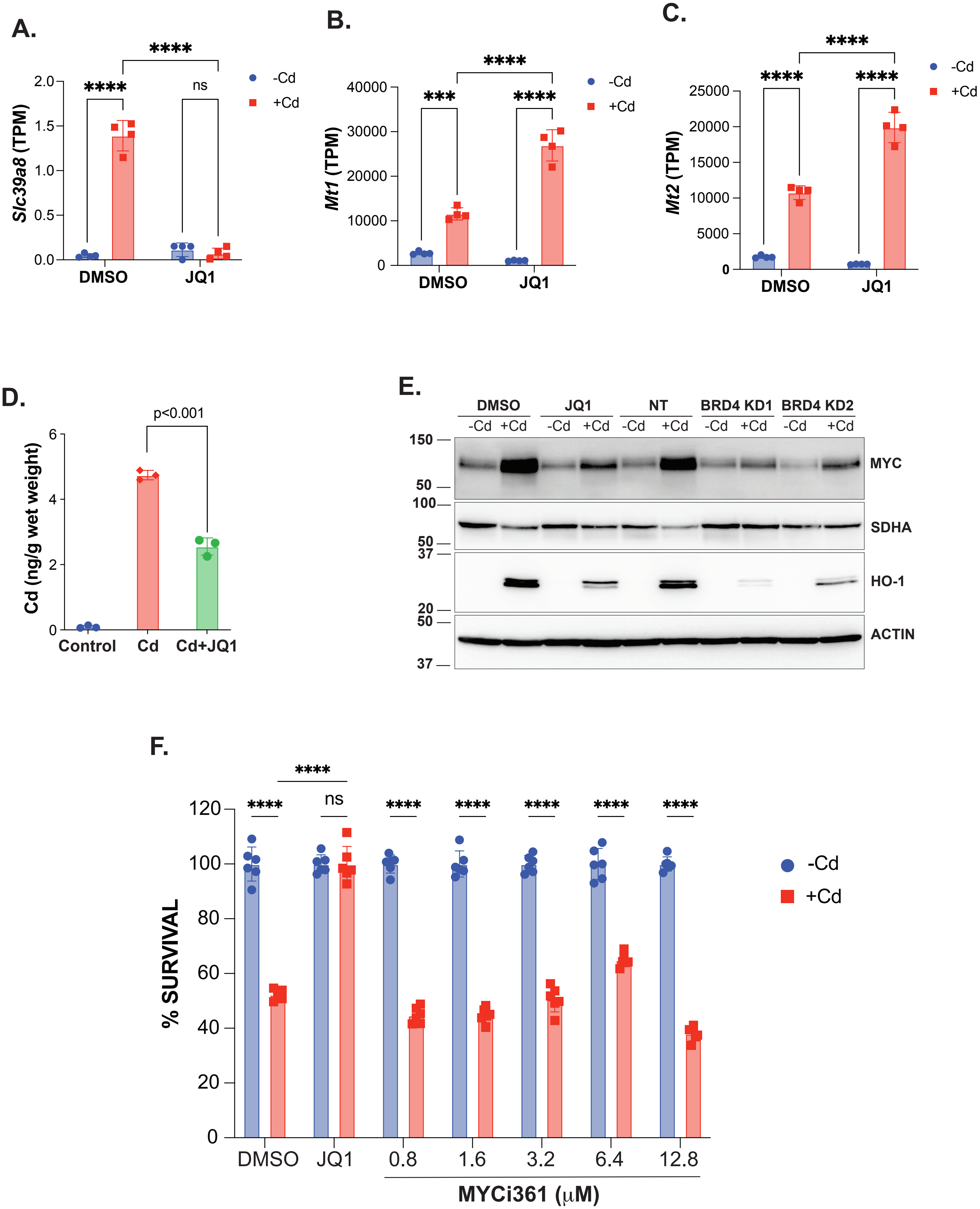


A.
Slc39a8 (TPM)
2.0
1.5
1.0
0.5
0.0
****
****
ns
DMSO
JQ1
-Cd
+Cd
B.
Mt1 (TPM)
40000
30000
20000
10000
0
***
****
****
DMSO
JQ1
-Cd
+Cd
C.
Mt2 (TPM)
25000
20000
15000
10000
5000
0
****
****
****
DMSO
JQ1
-Cd
+Cd
D.
Cd (ng/g wet weight)
6
4
2
0
p<0.001
Control
Cd
Cd+JQ1
E.
DMSO
JQ1
NT
BRD4 KD1
BRD4 KD2
-Cd +Cd -Cd +Cd -Cd +Cd -Cd +Cd -Cd +Cd
150
50
MYC
100
50
SDHA
37
20
HO-1
50
37
ACTIN
F.
% SURVIVAL
120
100
80
60
40
20
0
****
****
ns
****
****
****
****
****
DMSO
JQ1
0.8
1.6
3.2
6.4
12.8
MYCi361 (μM)
-Cd
+Cd

#### Figure S9

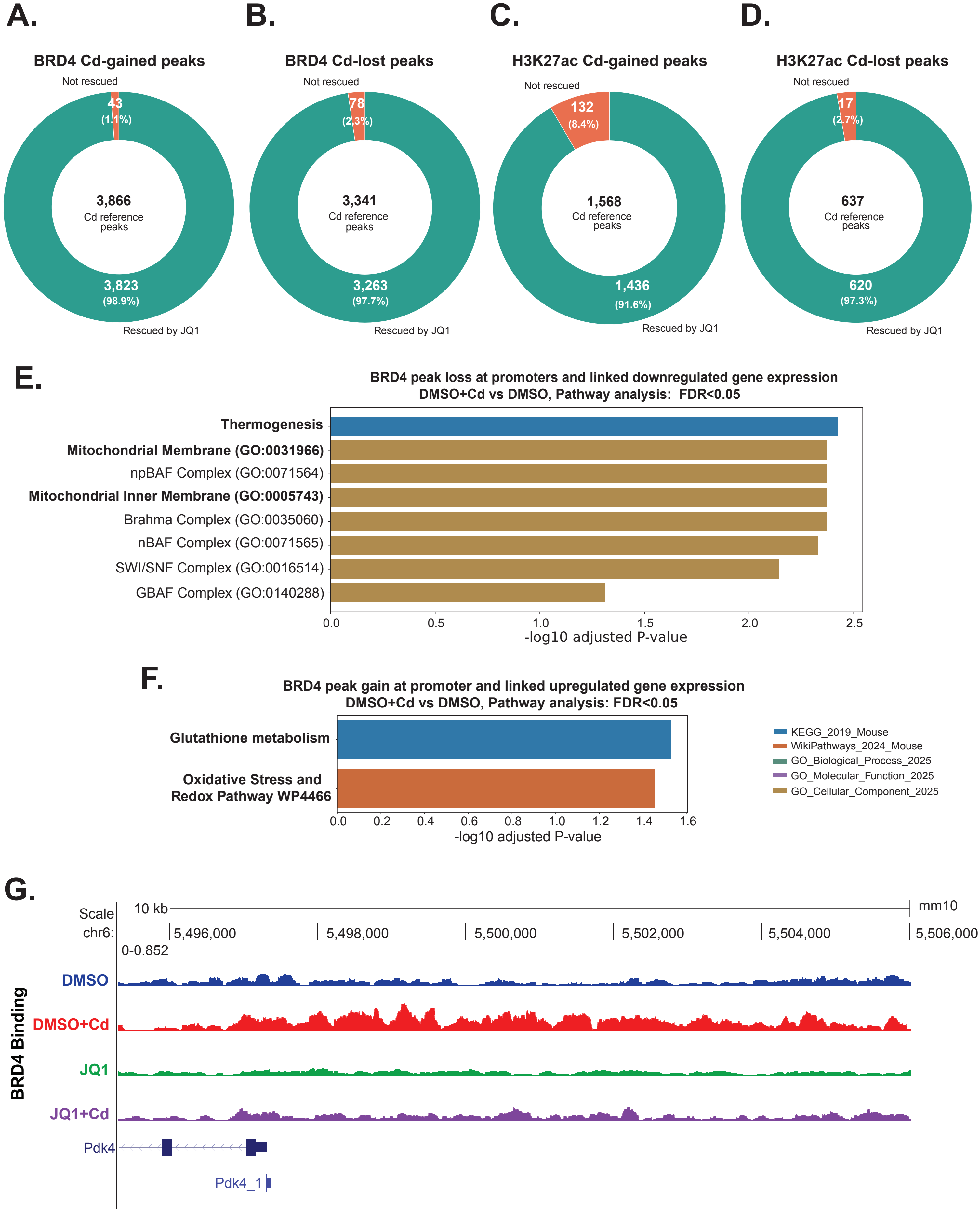


A.
BRD4 Cd-gained peaks
Not rescued
43
(1.1%)
3,866
Cd reference peaks
3,823
(98.9%)
Rescued by JQ1
B.
BRD4 Cd-lost peaks
Not rescued
78
(2.3%)
3,341
Cd reference peaks
3,263
(97.7%)
Rescued by JQ1
C.
H3K27ac Cd-gained peaks
Not rescued
132
(8.4%)
1,568
Cd reference peaks
1,436
(91.6%)
Rescued by JQ1
D.
H3K27ac Cd-lost peaks
Not rescued
17
(2.7%)
637
Cd reference peaks
620
(97.3%)
Rescued by JQ1
E.
BRD4 peak loss at promoters and linked downregulated gene expression
DMSO+Cd vs DMSO, Pathway analysis: FDR<0.05
Thermogenesis
Mitochondrial Membrane (GO:0031966)
npBAF Complex (GO:0071564)
Mitochondrial Inner Membrane (GO:0005743)
Brahma Complex (GO:0035060)
nBAF Complex (GO:0071565)
SWI/SNF Complex (GO:0016514)
GBAF Complex (GO:0140288)
0.0 0.5 1.0 1.5 2.0 2.5
-log10 adjusted P-value
F.
BRD4 peak gain at promoter and linked upregulated gene expression
DMSO+Cd vs DMSO, Pathway analysis: FDR<0.05
Glutathione metabolism
Oxidative Stress and Redox Pathway WP4466
0.0 0.2 0.4 0.6 0.8 1.0 1.2 1.4 1.6
-log10 adjusted P-value
KEGG_2019_Mouse
WikiPathways_2024_Mouse
GO_Biological_Process_2025
GO_Molecular_Function_2025
GO_Cellular_Component_2025
G.
Scale
10 kb
mm10
chr6:
5,496,000 5,498,000 5,500,000 5,502,000 5,504,000 5,506,000
0-0.852
BRD4 Binding
DMSO
DMSO+Cd
JQ1
JQ1+Cd
Pdk4
Pdk4_1

**Figure S10**

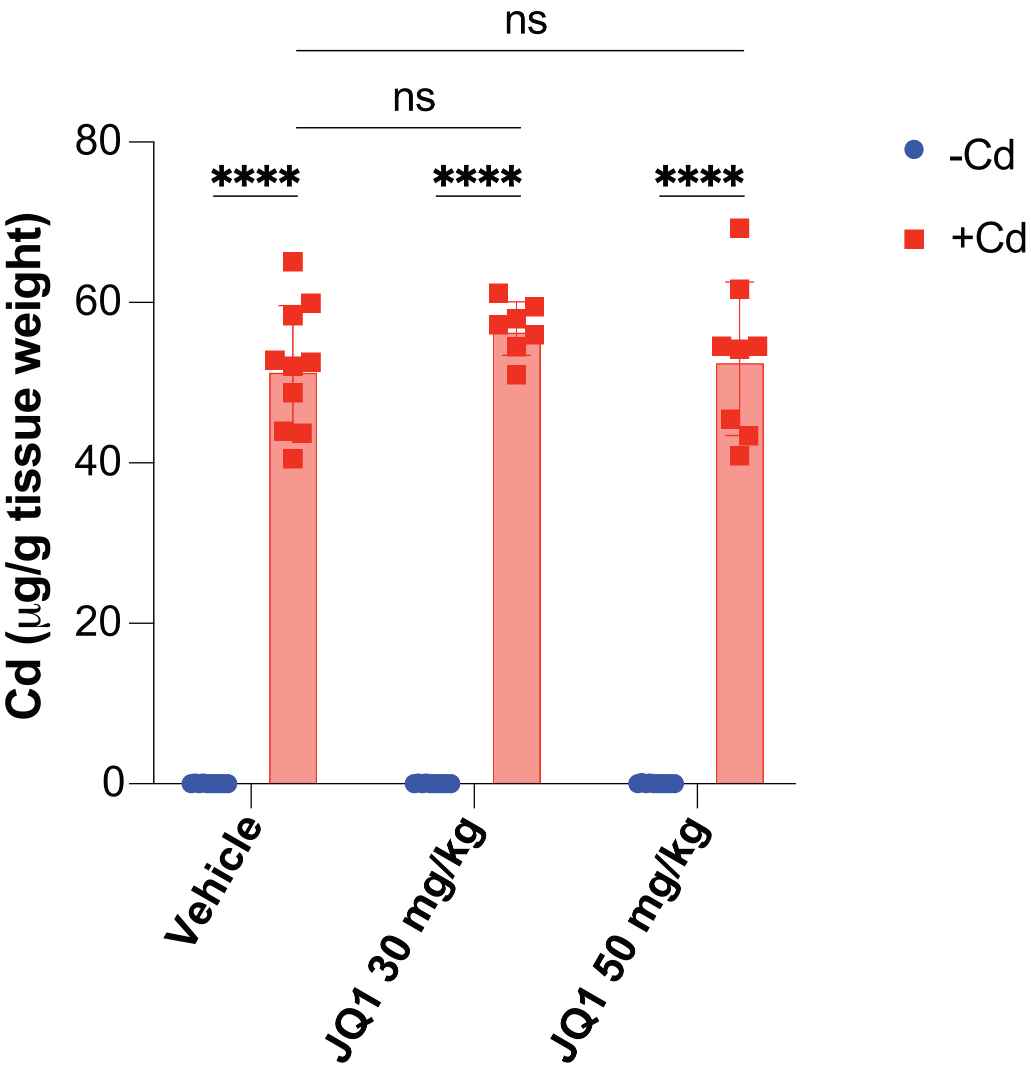

ns
ns
****
****
****
-Cd
+Cd
Cd (μg/g tissue weight)
80
60
40
20
0
Vehicle
JQ1 30 mg/kg
JQ1 50 mg/kg
